# SRPK governs hierarchical and directional post-translational modulation of Fragile-X Related protein function

**DOI:** 10.64898/2026.12.11.772577

**Authors:** Paulina J. Czapnik, Magda Liczmanska, Magdalena Sovakova, Elizabeth K.J. Hogg, Fiona Brown, Robert Gourlay, Thomas Macartney, Rachel Toth, Jennifer Thomson, Renata Soares, Iolo Squires, Marek Gierlinski, Francisco Bustos, Greg M. Findlay

## Abstract

Intellectual disabilities (ID) are common neurodevelopmental disorders characterised by defective cognitive and adaptive capability. A major cause of ID is dysregulation of signalling pathways that modulate neuronal transcription and translation. Here, we uncover a novel pathway in which Ser-Arg Protein Kinase (SRPK) directly phosphorylates the C-terminus of FXR2, a member of the Fragile-X Related RNA binding protein family that is mutated in Fragile-X Syndrome and regulates translation in neurons. Quantitative interactomics reveals a major role for SRPK in modulating recruitment of signalling complexes to FXR2, including Casein Kinase 2. SRPK phosphorylation of FXR2 at basophilic motifs blocks CK2 recruitment, preventing phosphorylation of acidophilic motifs and FXR2 methylation. This in turn creates an ‘electrostatic switch’ by which SRPK promotes FXR2 mRNA binding. Our results therefore reveal a C-terminal regulatory hub from which SRPK governs FXR2 protein:protein interactions and post-translational regulation of function. Furthermore, these data suggest strategies by which FXR protein function can be directionally modulated using protein kinase inhibitors, which may have utility in treating Fragile-X Syndrome.

## INTRODUCTION

Intellectual disabilities (IDs) are a heterogenous group of neurodevelopmental disorders that affect an estimated 1 – 3% of the world population (Maulik et al., 2011). ID is characterised by difficulties with adaptive and cognitive functioning, and an inability to acquire social and practical skills necessary to meets demands of daily life (Patel et al., 2020). ID thereby presents major challenges for affected individuals, their families, and healthcare systems.

Genetic and environmental factors are a major underlying cause of IDs, and can be best conceptualized as alterations in metabolism, gene expression and signalling pathways important for correct neuronal functioning (Hou and Zheng, 2024; Quach et al., 2021). Genetic IDs are frequently caused by mutations in genes encoding signalling enzymes, such as protein kinases (Chiurazzi et al., 2008; Neri et al., 2018). Therefore, it is hypothesised that disruptions to signalling pathways important for proper brain development contribute significantly to IDs (Hou and Zheng, 2024). In fact, dysregulation of protein kinases including Traf2- and Nck-interacting kinase (TINK) (Anazi et al., 2016; Wang et al., 2016), Cyclin-dependent kinase-like 5 (CDKL5) (Baltussen et al., 2018; Muñoz et al., 2018) and Dual specificity tyrosine phosphorylation-regulated kinase (DYRK)1A (Duchon and Herault, 2016; Widowati et al., 2018) is implicated in neurodevelopmental disorders and IDs (for detailed review see (Nourbakhsh and Yadav, 2021). Therefore, understanding signalling pathways that are disrupted in ID could provide insight into the underlying pathology and serve as potential therapeutic targets to restore correct neuronal development and/or functioning.

Previous research has uncovered a novel ID signalling network centring on Ser-Arg Protein Kinase (SRPK), an evolutionary conserved family of constitutively active Ser/Thr kinases (Ghosh and Adams, 2011; Giannakouros et al., 2011; Lukasiewicz et al., 2007b; Nolen et al., 2004; Siebel et al., 1999). SRPKs are best known for regulating mRNA splicing by phosphorylation of Ser-Arg Rich Splicing Factors (SRSFs) at RS/SR motifs, driving their nuclear import and binding to spliceosome machinery to promote spliceosome assembly and splicing (Gui et al., 1994a, 1994b; Koizumi et al., 1999; Kuroyanagi et al., 1998; Wang et al., 1998) and/or directly via interaction with spliceosome complex components (Aubol and Adams, 2022). The three SRPK family members SRPK1 (Gui et al., 1994b), SRPK2 (Kuroyanagi et al., 1998) and SRPK3 (Nakagawa et al., 2005) exhibit tissue-specific expression patterns; SRPK1 is highly expressed in the testis, SRPK2 in the brain (Nakagawa et al., 2005; Papoutsopoulou et al., 1999; Wang et al., 1998) and SRPK3 is largely muscle-specific but with expression in critical brain regions (Nakagawa et al., 2005; Roychaudhury et al., 2024). Consistent with tissue specific expression, SRPKs also regulate processes including chromatin remodelling (Loomis et al., 2009), spermiogenesis and zygotic genome reprogramming (Gou et al., 2020; Papoutsopoulou et al., 1999), transcription, cell cycle, apoptosis (Jang et al., 2008), pluripotency and differentiation (Bustos et al., 2020, 2018), and neurodegeneration (Hong et al., 2012; Seo and Yeo, 2021; Wang et al., 2017).

SRPK has emerging functions in development of the nervous system. SRPK79D, a neuron-specific SRPK homolog in *Drosophila*, acts downstream effector of the pre-synaptic receptor LRP4 (Mosca et al., 2017) and functions in phosphorylation of Bruchpilot (BRP) active zone scaffold proteins supporting normal synaptic morphology and function (Driller et al., 2019; Johnson et al., 2009; Mosca et al., 2017; Nieratschker et al., 2009). Additionally, null mutants in *Drosophila* adults show impaired life expectancy and locomotor behaviour (Nieratschker et al., 2009).

Mammalian SRPK1 and SRPK2 phosphorylate the mammalian ortholog of the BRP scaffold proteins, suggesting that mammalian SRPKs participate in an evolutionarily conserved mechanism that controls axonal transport of active zone scaffold components in neurons (Driller et al., 2019; Müller et al., 2022). SRPK2 is expressed in the synapses of hippocampal neurons, where it regulates scaffold protein CAST1/ERC2 self-assembly and maintains homeostatic plasticity by phosphorylating Rab3-interacting molecule 1 (RIM1). This in turn affects synaptic transmission and possibly presynaptic assembly (Arancibia et al., 2019; Müller et al., 2022). Taken together these observations suggest that disruptions in SRPK function may contribute to ID.

SRPK family members are also mutated in ID. *SRPK3* variants cause X-linked intellectual disability, whilst *SRPK2* is mainly deleted, and *SRPK1* is less frequently mutated (Bustos et al., 2020; Chen et al., 2017; Hu et al., 2015; McRae et al., 2017; Niranjan et al., 2015; Roychaudhury et al., 2024). A knockout model of the *SRPK3* orthologue in zebrafish recapitulates human ID phenotypes including cerebellar atrophy and abnormal eye movement (Roychaudhury et al., 2024). The phosphorylation by SRPK of the E3 ubiquitin ligase RNF12/RLIM, which is mutated in the X-linked ID disorder Tonne-Kalscheuer syndrome (TOKAS) (Bustos et al., 2021, 2018; Frints et al., 2018; Hu et al., 2015; Tønne et al., 2015), regulates expression of neurodevelopmental genes (Bustos et al., 2020). Indeed, SRPK3 variants that cause X-linked ID impair its ability to phosphorylate RNF12 (Bustos et al., 2020). Other truncating or missense mutations of SRPK have also been identified in related neurodevelopmental disorders, including autism (Bonora et al., 2005; Stenson et al., 2020).

Here, we employ global phosphoproteomic screening data (Yang et al., 2025) to identify substrates of SRPK that are relevant for ID. We uncover a pathway in which SRPK directly phosphorylates the C-terminal intrinsically disordered region of Fragile-X Related (FXR)2, a member of an RNA binding protein family that is mutated in the common ID disorder Fragile-X Syndrome (Verheij et al., 1993; Zhang et al., 1995). Quantitative interactomics reveals a major role for SRPK phosphorylation in modulating recruitment of signalling complexes to FXR2, without widespread remodelling of FXR2 interaction with translational components. Notably, SRPK phosphorylation of FXR2 at basophilic motifs blocks interaction with Casein Kinase (CK)2, preventing phosphorylation of acidophilic motifs and FXR2 methylation. SRPK phosphorylation thereby promotes FXR2 interaction with mRNAs implicated in neurodevelopmental disorders, many of which also interact with FMRP that is mutated in Fragile-X Syndrome. Our results thereby uncover an ‘electrostatic switch’ by which SRPK governs FXR2 post-translational modification and function. This provides insight into mechanisms by which FXR proteins are controlled by signalling pathways during neurodevelopment and may be dysregulated in neurological diseases such as ID. Furthermore, our data suggest strategies by which FXR protein function can be chemically modulated, which may have utility in treating Fragile-X Syndrome.

## MATERIALS AND METHODS

### Cell culture and transfections

Male mouse embryonic stem cells (mESCs; CCE line) were sourced from Janet Rossant’s lab at SickKids Research Institute, Toronto and cultured on 0.1% Porcine Gelatin [w/v] coated dishes with DMEM with 10% FBS (v/v), 5% knockout serum replacement (KSR) (v/v), 2 mM glutamine, 0.1 mM non-essential amino acids (NEAA), 1 mM sodium pyruvate, 50 U penicillin, 50 μg/mL streptomycin (all Thermo Fisher Scientific), 0.1 mM β-mercaptoethanol (Sigma-Aldrich) and 20 ng/ml GST-tagged Leukaemia inhibitory factor (GST-LIF, DU1715) (Medical Research Council Protein Phosphorylation and Ubiquitin Unit Reagents and Services, University of Dundee [MRC-PPU R&S] http://mrcppureagents.dundee.ac.uk) at 37°C and 5% CO2. Cells were passaged at 70-80% confluency. All cells were tested monthly for mycoplasma contamination. mESCs were transfected with Lipofectamine LTX (Thermo Fisher Scientific, 15338100) accordingly to the manufacturer instructions. The next day, all mESCs transfected with puromycin resistant plasmids were selected with 2 µg/mL puromycin (Sigma-Aldrich, P9620) for 18 h unless specified otherwise.

### Generation of *Fxr2*^−/−^ mESCs by CRISPR/Cas9 genome editing

*Fxr2*^−/−^ mESCs were generated using CRISPR (Clustered Regularly Interspaced Short Palindromic Repeat)-Cas9 gene editing (Doudna and Charpentier, 2014). mESCs were co-transfected with paired guide RNAs, pBabeD P U6 plasmid expressing sense guide RNA (gRNA) targeting *Fxr2* exon 8 and puromycin resistant cassette and pX335 expressing antisense guide targeting *Fxr2* exon 8 together with Cas9 D10A nickase (MRC-PPU R&S) to induce single-strand DNA breaks (Chiang et al., 2016). After 24 h transfected cells were selected with 3 µg/mL puromycin (Sigma-Aldrich, P9620) for 48 h. Cell pools were screened via immunoblotting for reduction of FXR2 protein. Cells were subjected to single cell sorting by flow cytometry into 96-well cell culture plates. Single mESC clones were expanded, screened by immunoblotting, and genomic DNA sequenced to confirm gene editing. All CRISPR cDNA clones and sequences can be found at MRC-PPU R&S (https://mrcppureagents.dundee.ac.uk).

### PiggyBac rescue of HA-FXR2 expression in *Fxr2*^−/−^ mESCs

*Fxr2 ^−/−^* mESCs were transfected with pPiggyBac CAG Pr-mHA-FXR2-P2A (MRC-PPU R&S, DU79162) and Super PiggyBac Transposase expression vector (System Bioscience, PB210PA-1, gift from Dr. Barbara Mojsa, University of Dundee) in a 5:1 molar ratio, cultured for 48 h, then selected for 3-5 days with 2 µg/mL puromycin. After initial testing for HA-FXR2 expression by immunoblotting, *Fxr2 ^−/−^*+ pB-HA-FXR2 positive mESCs were subjected to single-cell sorting and clone expansion on 96-well cell culture plates. Candidate *Fxr2 ^−/−^*+ pB-HA-FXR2 mESC clones were analysed by immunoblotting and immunofluorescence.

### Human induced pluripotent stem cell (hiPSC) cortical neuron differentiation

hiPSC (ChiPS4, Takara Bio Europe) cortical neuronal differentiation was optimised based on previously published protocols (Maroof et al., 2013; Menendez et al., 2011; Qi et al., 2017). hiPSCs were maintained on Geltrex (Gibco™, A1413302) in TESR media (Ludwig et al., 2006) containing 30 ng/mL recombinant human bFGF (Peprotech, 100-18B) and 10 ng/mL recombinant human Noggin (Peprotech, 120-10C) by the Human Pluripotent Stem Cell Facility, University of Dundee. hiPSCs were plated at 6×10^4^ cells/cm² and maintained for two days before differentiation. Differentiation was performed in 3 stages: Stage 1 – Differentiation from hiPSC to Neuroepithelial-like cells (NECs) (Day 1 -6): Cells were washed with PBS and replaced with freshly prepared DMEM F12, 1x N2 (Gibco^TM^, 7502001), 1x B27 (Gibco^TM^, 17504044), 0.2 µM LDN193189 (Sigma-Aldrich, SML0559), 10 µM SB431542 (Selleckchem, S1067), and 5 µM XAV939 (Selleckchem, S1180). Media was then changed daily for 6 days. Stage 2 – Differentiation from NECs to Neural progenitor-like cells (NPCs) (Day 6 - 12): NECs were collected for experimental analysis, remaining cells were detached using Accutase (Gibco^TM^, A1110501), centrifuged at 300 x g for 5 min and resuspended in DMEM F12, 1x N2, 1x B27, 0.2 µM LDN193189, 10 µM SB431542, and 5 µM XAV939, 0.1 µM all-trans retinoic acid (RA; Sigma-Aldrich, R2625) and 10 µM Y27632 (Tocris Bioscience, 1254/10). NECs were plated at 1×10^5^ cells/cm² and media changed daily until day 12. Stage 3 – Differentiation from NPCs to immature cortical neurons (iCN) (Day 12 +): NPCs were collected for experimental analysis, and remaining NPCs differentiated to iCN in DMEM F12, 1x N2, 1x B27, 2.5 µM DAPT (Tocris Biosciences, 2634), 0.1 µM Dibutyryl-cAMP (Tocris Bioscience, 1141), 0.5 µM RA, 200 ng/mL ascorbic acid (Sigma-Aldrich, A8960), 10 µg/mL human BDNF (Qkine, QK050), 10 µg/mL human GDNF (Qkine, QK051), and 10 µM Y27632 for 24 h after passaging. Cells were washed with PBS, resuspended in media, replated at 1.5×10^5^ cells/cm², and media changed every day during neuronal maturation.

### Pharmacological treatment

mESCs and hiPSCs were treated with pharmacological inhibitors at concentrations and times indicated. Kinase inhibitors used were SRPKIN-1 (MedChemExpress, HY-116856) (Hatcher et al., 2018a). SGC-CK2-1 (Merck, SML2951) and SGC-CK2-1N (Merck, SML3294) (Wells et al., 2021). All compounds were diluted according to the manufacturer’s instructions.

### Immunoblotting and Phos-tag immunoblotting

Protein samples were analysed on NuPAGE 4–12% Bis–Tris SDS-PAGE gels. For Phos-tag™ SDS-PAGE protein samples were supplemented with 10 mM MnCl_2_ and loaded on freshly prepared 8% SDS-PAGE gels containing 0.375 M Tris-HCl pH 8.8, 0.001% SDS, 0.1 mM or 0.16 mM MnCl_2_, and 50 μM or 75 μM Phos-tag reagent. Gels were washed 3 times with transfer buffer (48 mM Tris-HCL pH 8.3, 39 mM Glycine, 20% Methanol) containing 20 mM EDTA and once with transfer buffer without EDTA for 10 min. Proteins were transferred to polyvinylidene fluoride (PVDF) or nitrocellulose membranes and blocked with 5% skimmed milk [w/v] or BSA (w/v) in 0.1% TBS-T (20 mM Tris–HCl pH 7.5, 150 mM NaCl, 0.2% [v/v] Tween-20 [Sigma-Aldrich]) at 4°C for 1 h before incubation with primary antibodies overnight (Table S1). HA-HRP conjugated primary antibodies were incubated for 1 h at room temperature. Membranes were washed 3 times in 0.1% TBS-T for 10 min before and after incubation with secondary antibody for 1 h. Membranes were subjected to chemiluminescence or fluorescence detection with Immobilon Western Chemiluminescent HRP (Horseradish Peroxide) substrate (Millipore) using a Gel-Doc XR+ System (Bio-Rad), ChemiDoc MP Imaging System or Li-COR Odyssey DLx Bioscience system. All protein signals were quantified using Image Lab v6.1 (Bio-Rad) or Image Studio Lite V5.2.5 (LI-COR Biosciences).

### Plasmid cDNA and site-directed mutagenesis

All cDNA plasmids were generated by MRC-PPU R&S, verified by sequencing (MRC-PPU DNA Sequencing Service or Plasmidosaurus), and can be found at MRC-PPU R&S (https://mrcppureagents.dundee.ac.uk) (Table S2). Plasmid DNA was isolated from DH5α *E.coli* using Qiagen QIAprep Spin Miniprep Kit or DNA Hispeed Midi or Maxi Kit according to the manufacturer’s instructions. Site-directed mutagenesis was carried out using either KOD Hot Start DNA Polymerase (Merck, 71086) or the NEBuilder® HiFi DNA Assembly Kit (New England Biolabs, E5520) following the manufacturer’s instructions. Primers for the mutations were designed using SnapGene software. Before PCR, samples were incubated with DpnI enzyme at 37°C for 30 mins to digest the template DNA, followed by heat inactivation of DpnI at 80°C for 20 mins. Subsequently, the assembly reaction was set up by incubating the samples in a thermocycler at 50°C for 60 mins. DH5α *E. coli* (MRC-PPU R&S) were transformed with 2 µl of the assembled product, colonies inoculated overnight in LB ampicillin and then purified using the QIAprep spin miniprep kit (Qiagen). All introduced mutations were verified on a Qiagen Biorobot 9600s by the MRC-PPU R&S DNA sequencing service (https://dnaseq.co.uk).

### Protein purification

All GST-tagged proteins were cloned into pGEX6P1 vector (Cytiva). Human GST-SRPK2 WT and D541A (DU36135 and DU66209, respectively) were produced by MRC-PPU R&S (Yang et al., 2025). GST-FXR2 P476S P495N mutant was employed to improve purification (Edwards et al., 2020). GST-FXR2 P476S P495N was purified from BL21-CodonPlus (DE3)-RIPL Competent Cells (Agilent, 230280) as follows; a single colony was grown overnight on LB ampicillin (100 μg/mL) plates then transferred to 2 L of liquid LB media containing ampicillin 100 μg/mL and cultured at 37°C, 5% CO_2_ at 180 rpm until OD_600_ reached 0.8. GST-FXR2 P476S P495N expression was induced with 10 μM IPTG at 15°C, 180 rpm overnight. Cells were harvested at 4200 x g in a JS 4.2 series rotor (Beckman Coulter) for 30 min at 4°C and resuspended in ice cold lysis buffer (50 mM Tris-HCl pH 7.5, 150 mM NaCl, 10% (v/v) glycerol), 1 mM DTT, and Complete EDTA-Free protease inhibitor cocktail tablets (Roche, 4693159001). Bacteria were sonicated with 4 x 15 s pulses, then lysate centrifuged at 40,000 x g for 25 min at 4°C. Supernatant was collected and incubated on Glutathione Sepharose 4B beads (MRC-PPU R&S) for 1.5 h at 4°C. Beads were washed 3 times with 50 mM Tris–HCl pH 7.5, 150 mM NaCl, 10% (v/v) glycerol, 1 mM DTT. Proteins were eluted using 10 μM of glutathione or cleaved using PreScission Protease (MRC-PPU R&S) at 4°C overnight. Supernatant was separated from beads using a Poly-Poly Chromatography column (BioRad, 7311550). Recombinant proteins were concentrated using a Amicon Ultra-15 Centrifugal Filter Unit 10 kDa molecular weight cut off (Millipore, UFC901008). Protein samples were aliquoted and flash-frozen in liquid nitrogen for storage at −80°C.

### *In vitro* kinase assays

0.4 µg GST-FXR2 P476S P495N or cleaved untagged FXR2 P476S P495N was phosphorylated *in vitro* by 0.1 µg of SRPK2 in kinase buffer (50 mM HEPES pH 7.4, 0.1 mM EGTA, 10 mM MgCl_2_, 2 mM DTT) in the presence of 2 mM ATP. Reactions were incubated at 30 min at room temperature, then stopped by adding LDS loading buffer and boiling for 5 mins. For *in vitro* thiophosphorylation assays, kinase and substrate were incubated in 25 mM HEPES pH 7.4, 10 mM MgCl_2_, 0.5 mM DTT at 30°C for 30 min at 1000 rpm in presence of 1 mM ATPγS (Allen et al., 2005).The reaction was quenched by adding 20 mM EDTA and proteins were alkylated with 2.5 mM p-Nitrobenzyl mesylate (PNBM) (Abcam, ab138910) at room temperature in the dark for 1 h. The reaction was stopped by adding LDS loading buffer. Samples were subjected to SDS-PAGE and immunoblotting with anti-thiophosphate ester antibody (Abcam ab92570) (Allen et al., 2007).

### Mammalian cell lysate preparation

Proteins from mESCs and hiPSCs were isolated in lysis buffer (20 mM Tris–HCl pH 7.4, 150 mM NaCl, 1 mM EDTA, 1% NP-40 [v/v], 0.5% sodium deoxycholate [w/v], 10 mM β-glycerophosphate, 10 mM sodium pyrophosphate, 1 mM NaF, 2 mM Na_3_VO_4_, and 0.1 U/ml Complete Protease Inhibitor Cocktail Tablets (Roche, 11873580001). BCA Protein Assay Kit (Thermo Fisher Scientific, 23225) was used to measure protein concentration of lysates according to the manufacturer’s instructions.

### Phosphoproteomic profiling

Full details of this protocol (Fernandez-Alonso et al., 2020) and the specific dataset analysed (EBI-PRIDE, dataset PXD069446) have been published previously (Yang et al., 2025). In brief, mESCs were cultured in LIF/FBS as described and treated with DMSO, 2 µM or 10 µM SRPKIN-1. Cells were then lysed, proteins extracted, and digested with trypsin. Phosphopeptides were enriched by using TiO_2_ microspheres (GL Sciences), followed by TMT labeling (Thermo Fisher Scientific). The samples were then fractionated through basic C18 reverse-phase chromatography (bRP) and analysed by Liquid Chromatography-Mass Spectrometry (LC-MS). The LC-MS data was processed using Proteome Discoverer software v2.2 (Thermo Fisher Scientific). To identify peptides that were significantly modified in abundance by 2 µM or 10 µM SRPKIN-1 treatment, the limma package (Bioconductor) was utilized.

### Phosphorylation site mapping by in-gel digestion and LC-MS analysis

For FXR2 phosphorylation site mapping *in vivo*, HA-FXR2 was immunoprecipitated from 8 mg of lysate obtained from WT mESCs transfected with pCAGGS puro HA mouse FXR2 (MRC-PPU R&S, DU61467) and treated with DMSO or 2 μM SRPKIN-1 for 4 h. Four biological replicates were collected. For FXR2 phosphorylation site mapping *in vitro*, kinase assays were performed with GST-FXR2 and GST-SRPK2 for at 30°C for 30 mins.

Samples were run on SDS-PAGE and stained with InstantBlue Coomassie Protein Stain (Abcam, ab119211) for 30 mins. Gels were imaged and destained in water overnight. FXR2 protein bands were excised and cut into pieces, then washed sequentially for 10 min in 0.5 mL water, 50% acetonitrile, 0.1 M NH_4_HCO_3_, 50% acetonitrile/50 mM NH_4_HCO_3_. Gel pieces were alkylated with 75 μL of 10 mM DTT/0.1 M NH_4_HCO_3_ on a shaker at 37°C for 20 min and 75 μL of 50 mM iodoacetamide/0.1 M NH_4_HCO_3_ for 20 mins. Sample were washed in 50 mM NH_4_HCO_3_ and 50% acetonitrile/50 mM NH_4_HCO_3_ for 10 min to remove residual stain and shrunk with 0.3 mL acetonitrile for 15 min. Supernatant was removed from samples and gel pieces dried in Speed-Vac. Gel pieces were swollen with 75 μL of 25 mM Triethylammonium bicarbonate containing 5 μg/mL Trypsin and incubated at 30°C overnight. An equivalent volume of acetonitrile was added to enhance digestion and incubated for 15 min. Supernatant was removed and frozen on dry ice, then dried using a SpeediVac. Meanwhile, remaining gel pieces were incubated with 100 μL 50% acetonitrile/2.5% formic acid for another 10 min. The resulting supernatant was added to dried samples, then dried again using a SpeediVac. All washing steps were performed on Thermo shaker at 1000 rpm, room temperature unless otherwise stated.

LC-MS and data analysis were performed by the MRC-PPU Mass Spectrometry Facility, University of Dundee. Mass Spectrometry data was acquired in data-dependent acquisition mode (DDA) using an Orbitrap Exploris 240 or Orbitrap Exploris 480. In each case MS1 spectra were acquired at a resolution of 60,000 mass/charge ratio (m/z) for a mass range of 375-1500 m/z. Ions with signal threshold ≥5000 were selected for MS2 analysis and fragmented using 30% collisional-induced dissociation. The fragment ions were trapped and detected in rapid scan mode (30 sec). Data was analysed for phosphorylation using Proteome Discoverer v.2.4 and Mascot using MRC_Database_1 (>2000 sequences) (2,110 sequences; 1,374,911 residues). Parameters used were the following: Variable modifications: Oxidation (M), Dioxidation (M), Phospho (STY); Fixed modifications: Carbamidomethyl (C), Enzyme: Trypsin/P, Maximum missed cleavages: 2, Precursor tolerance: 10ppm, MS2 tolerance: 0.06Da, Minimum score peptides: 17. Phospho-site assignment probability was estimated via Mascot and IMP-ptmRS (Proteome Discoverer v.2.4). 14 Mass-spectrometry extracted ion chromatograms (XIC) were analysed in FreeStyle software 1.8 SP2 (Thermo Scientific). Quantitative data was obtained from peak area of the spectra corresponding to specific phosphopeptide m/z ratio and retention time. Peak area values across four biological replicates were collected and normalised to DMSO.

### Affinity Purification Mass Spectrometry (AP-MS)

*Fxr2*^−/−^ and *Fxr2*^−/−^+ pB-HA-FXR2 mESCs were plated at 4×10^6^ cells/10 cm dish and treated next day with DMSO or 2 µM SRPKIN-1 for 4 h. Cells were collected, washed twice with cold PBS and lysed with 1 mL of IP lysis/wash buffer (25 mM Tris-HCl pH 7.4, 150 mM NaCl, 1% NP-40 (v/v), 5% Glycerol (v/v), 1x Complete Mini, EDTA-Free Protease Inhibitor (Roche, 4693159001) and 1x PhosSTOP™ (Roche, 4906845001). Lysates were vortexed, incubated on ice for 10min and spun down at 16,000 x g for 15 mins to remove cell debris. 2 mg/mL protein was added to 50 µL Anti-HA Magnetic Beads (Thermo Fisher Scientific, 88836) and incubated with rotation for 2 h at 4°C. Beads were collected on a magnetic stand and washed 5 times with 600 µL of IP lysis/wash buffer. HA-FXR2 protein complexes were eluted from magnetic beads twice with 25 µL of Lysis/Wash plus 2 mg/mL HA-peptide (YPYDVPDYA; MRC PPU R&S, EP4672) on a shaking heat block at 23°C and 500 rpm for 15 min.

Samples were prepared for mass spectrometry with S-Trap micro spin column digestion protocol (PROTIFI, C002-MICRO-0040PK) according to the manufacturer’s instructions. All biological replicates were processed in parallel in LoBind Eppendorfs. An equal volume of 2x buffer (10% SDS, 100 mM TEAB pH 8.5) was added to each sample to achieve the appropriate final concentration. Samples were reduced with TCEP ((Tris(2-carboxyethyl)phosphine) at a final concentration of 5mM and incubated at 55°C for 15 min, then alkylated at room temperature for 10 mins with 2 µL of 500 mM MMTS (Methyl Methanethiosulfonate, Thermo Fisher Scientific, 23011) in isopropanol (final concentration 20 mM) and acidified with 5 µL of 27.5% phosphoric acid. 330 µL of binding/wash buffer (100 mM TEAB in 90% MeOH) was added to each sample and mixed. Proteins were captured on S-Trap micro column by centrifugation at 4000 x g for 30 secs, then washed 3 times with 330 µL of binding/wash buffer.

Residual binding/wash buffer was removed by an additional spin at 4000 x g for 1 min. Isolated proteins were digested with 1 µg of trypsin in 20 µL of digestion buffer (50 mM TEAB) for 2 h at 47°C in water humid heat block. Peptides were eluted from the columns by three 40 µL elutions with 40 µL 50 mM TEAB, 0.2% formic acid, 50% acetonitrile. Columns were spun down after each elution step at 4000 x g for 1 min, and pooled peptides dried using a SpeediVac.

LC-MS and data analysis was performed by the MRC-PPU Mass Spectrometry Facility, University of Dundee. LC-MS was performed using a Vanquish Neo coupled to an Orbitrap Astral mass spectrometer and data was acquired in Data Independent mode with scan range of 380-980 m/z. The following machine setting were used: MS1 resolution of 240,000 m/z with polarity set to positive, 40% RF lens and normalised automatic gain control target of 500%. The data independent acquisition settings were the following: precursor mass range was set to 380-980, 4m/z window isolation width with window placement optimisation, normalised HCD collision energy set to 25%, 150-2000 m/z scan range, RF lens was 40%, 500% was used as normalised AGC target, 3 ms maximum injection time, time loop control was also used and set to 0.6 seconds.

Raw data was analysed using Dia-NN 2.0 Academia (Demichev et al., 2020). Obtained data was searched for mouse peptides of length 7-30 amino acids with fragment ion mass range 200-1800 m/z, and precursor mass range 300-1800 m/z. Output was filtered at 1% FDR. Only proteins with ≥2 peptides were used for analysis. Protein groups with ≤75% valid values with at least one condition were removed. Raw intensities were transformed to log_2_, normalised with global median and missing values imputed. Moderate T-test was performed using the Limma statistical package to identify proteins with differential abundance, and Curtain 2.0 (www.curtain.proteo.info/#/) was used to generate volcano plots. Database for Annotation, Visualization, and Integrated Discovery (DAVID) bioinformatic tool (www.davidbioinformatics.nih.gov/) was used for Functional Annotation.

### Oligo d(T)25 mRNA pulldowns

The protocol was adapted from (Chen et al., 2024). All steps were performed under RNase-free conditions and at 4°C unless specified. mESCs were lysed with 700 µL ice-cold mRNA pull down RNase-free lysis buffer (50 mM HEPES pH 7.4, 150 mM NaCl and 1mM EDTA) via homogenisation with syringe and needle (23 gauge) or QIAshredder (Qiagen, 79656). Lysates were cleared via centrifugation at 16000 x g for 15 min or 4 min at 4°C, respectively. Lysates were then treated with 0.2 µL of either RNaseA/T1 mix (Thermo Scientific, EN0551) or vehicle (50% Glycerol, 20 mM Tris-HCl pH 7.5) per 100 µg of protein and incubated at 37°C for 1 h with inversion every 10 mins. 30 μl of oligo(dT)25 magnetic beads (New England Biolabs, S1419S) were added and incubated for 1 h with rotation. Oligo d(T)25 beads were collected on magnetic rack and flow-through saved for analysis. Beads were then washed 4 times with 700 µL of RNase-free lysis buffer, and bound mRNA-protein complexes eluted by boiling with 2x LDS at 95°C for 5 mins.

### FXR2 RNA interaction analysis

FXR2 interacting mRNAs were identified using publicly available eCLIP data (ENCFF111LMZ, ENCFF315HYU and ENCFF112MVG) deposited on the ENCODE repository (https://www.encodeproject.org) (Kagda et al., 2025). Raw data for FXR2 interacting RNAs generated by Yeo lab (Van Nostrand et al., 2020, 2016) was analysed by the Data Analysis Group, University of Dundee and results deposited on (https://www.compbio.dundee.ac.uk/user/mgierlinski/eclip_annot/doc/report.html) along with ENCODE accession numbers of the datasets.

### Data analysis

Each experiment was performed at least 3 times unless otherwise stated. For statistical analysis, at least 3 biological replicates were used, with individual points representing a single biological replicate. XIC (extracted-ion chromatogram) data from mass spectrometry was obtained using Freestyle software (Thermo Fisher Scientific). Immunoblots were quantified through densitometric analysis in Image Lab (BioRad v6.1) or Image Studio (Li-Cor Bioscience V5.2.5) software, with data presented as the mean ± SEM of at least three biological replicate using GraphPad Prism. Paired t-test were performed for both mass spectrometry data and blot signal intensity analysis using GraphPad Prism V10.00 software. Statistical significance is indicated by p-values on graphs.

## RESULTS

### Global phosphoproteomics identifies putative Ser-Arg Protein Kinase (SRPK) substrates that are implicated in ID

We previously performed a global phosphoproteomic screen to identify novel SRPK substrates (Yang et al., 2025) (EBI-PRIDE, dataset PXD068224). Mouse embryonic stem cells (mESCs) were treated with 2 μM or 10 μM of the potent and selective SRPK inhibitor SRPKIN-1 (Hatcher et al., 2018b) to identify phosphopeptides that are significantly downregulated in response to SRPK inhibition (Fig. 1A, denoted in red). This identifies a cohort of potential SRPK substrate phosphopeptides, which we interrogated for proteins that may be relevant for ID. Prominent in this cohort is the S602/S604 motif (human S601/S603) from Fragile-X Related (FXR)2 (Fig. 1A), a member of a RNA binding protein family mutated in Fragile-X Syndrome, a common genetic form of ID (Kirkpatrick et al., 2001; Turner et al., 1996; Verheij et al., 1993; Zhang et al., 1995). See (https://www.compbio.dundee.ac.uk/user/mgierlinski/temp/phospho_srpk/report.html) for full summary of the data and analysis. Of five high confidence FXR2 phosphopeptides that are significantly changed in abundance (FDR < 5%) upon SRPK inhibition with either 2 μM or 10 μM SRPKIN-1 (Fig. 1A; Table 1), two containing the FXR2 S602/S604 phosphorylation motif are significantly downregulated (Fig. 1A, denoted in red; Fig. 1B, Table 1). Interestingly, another three phosphopeptides containing a total of five phosphorylation sites (T413, S525, S534 and T453 and S455) are significantly upregulated upon SRPK inhibition (Fig. 1A, denoted in green; Fig. 1C, Table 1). This suggests that SRPK activity not only promotes FXR2 phosphorylation, it also inhibits FXR2 phosphorylation at distinct phosphomotifs, presumably via an indirect mechanism.

**Figure 1:**
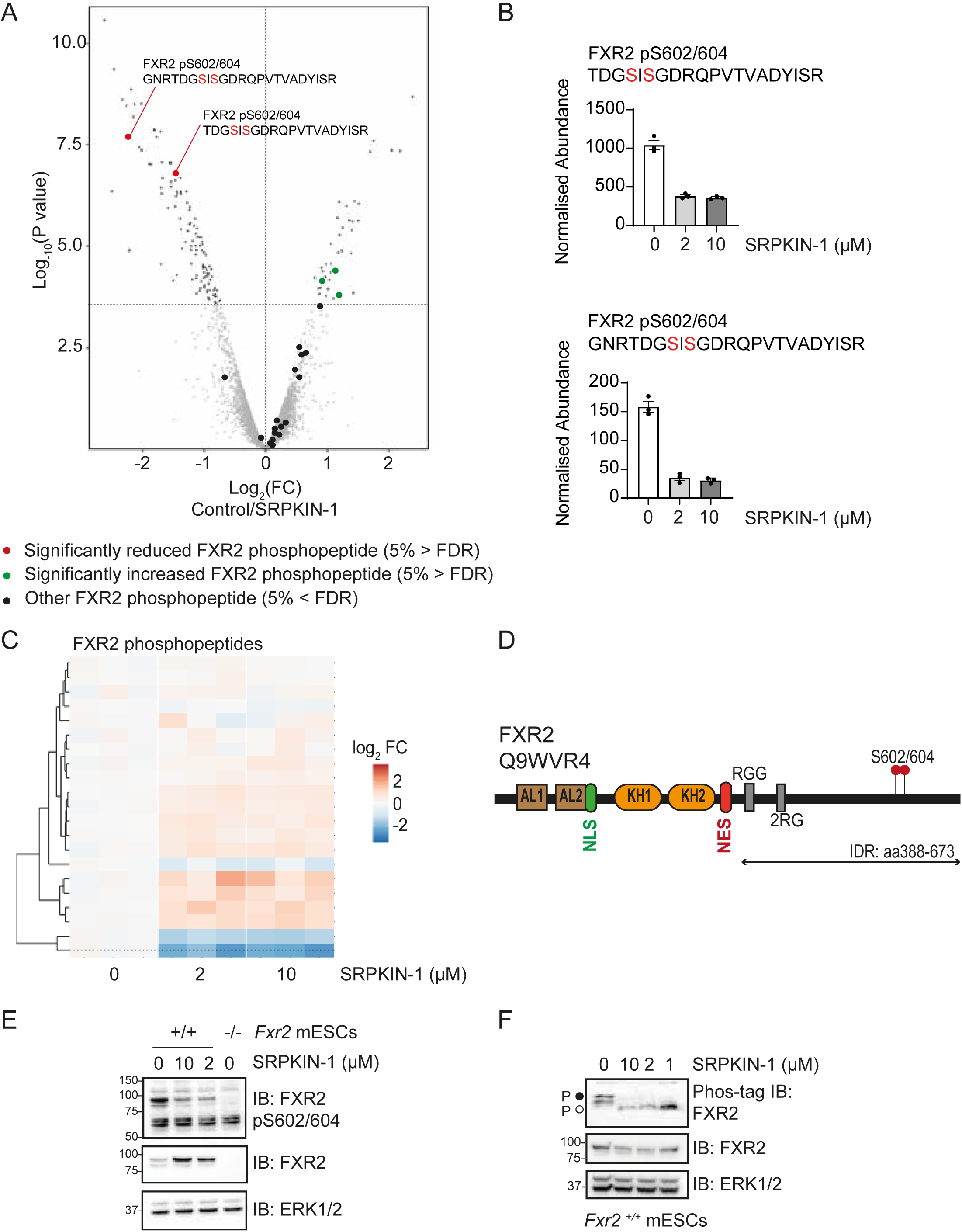
Global phosphoproteomics identifies Fragile-X Related (FXR)2 as a potential SRPK substrate. (A) Volcano plot of phosphopeptide abundance in 2 µM SRPKIN-1 compared to DMSO control. The Y-axis value above the dotted corresponds to False Discovery Rate (FDR) <5%, log_2_ FC represents the fold change in phosphopeptide abundance, positive log_2_ FC values indicate an increase and negative log_2_ FC values indicate a decrease in phosphopeptide abundance following SRPKIN-1 treatment. FXR2 phosphopeptides that are significantly decreased in abundance following SRPK inhibition are shown in red, those that are significantly increased are shown in green, those that are not significantly changed are shown in black. (B) Abundance of two phosphopeptides containing the FXR2 S602/S604 motif upon DMSO, 2 µM, and 10 µM SRPKIN-1 treatment. Data are presented as mean ± standard deviation (SD) (n=3). (C) Hierarchical cluster showing change in abundance of all FXR2 phosphopeptides identified by phosphoproteomics (n=3). (D) Position of FXR2 S602/S604 motif. AL = Agenet-like domain, NLS = Nuclear localisation signal, KH = K-homology domain, RGG/2RG = predicted RGG/2RG box RNA binding motifs. (E) *Fxr2*^+/+^ and *Fxr2*^−/−^ mESCs were treated with the indicated concentrations of SRPKIN-1 for 4 h, followed by immunoblotting (IB) for FXR2 phospho-S602/S604 and total FXR2. ERK1/2 is included as a loading control. Data are representative of 3 independent replicates. (F) *Fxr2*^+/+^ mESCs were treated with the indicated concentrations of SRPKIN-1 for 4 h, followed by Phos-tag and regular immunoblotting (IB) for FXR2. ERK1/2 is included as a loading control. Data are representative of 3 independent replicates.

**Table 1.** List of all FXR2 phosphopeptides detected by global phosphoproteomics. Differential expression (DE) of phosphopeptides between control (DMSO) and SRPK inhibitor (SRPKIN-1) is represented as Log2FC. Negative Log2FC indicates decreased abundance and positive Log2FC indicates increased abundance upon SRPK inhibition. Phosphopeptides were considered significantly changed if FDR < 0.05 % (5%). Identified phosphorylation sites (p-site) are denoted by lower case eg. ‘s’ within phosphopeptides. P-site position on the protein, Log2FC and FDR are shown in the table.

| **2µM SRPKIN-1 vs DMSO** |  |  |  |  |  |
| **Phosphopeptides** | **residue** | **position** | **P-site** | **Log2FC** | **FDR** |
|---|---|---|---|---|---|
| GNRTDGsIsGDRQPVTVADYISR | S,S | 7,9 | S602, S604 | -2.24 | 0.0000453 |
| TDGsIsGDRQPVTVADYISR | S,S | 4,6 | S602, S604 | -1.46 | 0.000178 |
| TDGsIsGDRQPVTVADYISR | S | 6 | S604 | -0.667 | 1 |
| TGGPAYGPSSDPSTAsETESEKR | S | 16 | S455 | -0.0878 | 1 |
| GNRTDGsISGDRQPVTVADYISR | S | 9 | S602 | 0.0663 | 1 |
| TGGPAYGPSSDPSTAsETESEK | S | 16 | S455 | 0.101 | 1 |
| GGLAsGGDVEPGLPVEVR | S | 5 | S6 | 0.13 | 1 |
| GNRtDGsIsGDRQPVTVADYISR | T,S,S | 4,7,9 | T599, S602, S604 | 0.159 | 1 |
| GPSENGELsAPLELGSLVNGVS | S | 9 | S660 | 0.194 | 1 |
| AsLLGDMHFR | S | 2 | S192 | 0.213 | 1 |
| YNsSSISSVLK | S | 3 | S505 | 0.223 | 1 |
| RTGGPAYGPSSDPSTASETESEKR | T/S/Y | NA | Unspecified | 0.269 | 1 |
| TGGPAYGPSSDPsTAsETESEK | T,S | 14,16 | T453, S455 | 0.496 | 1 |
| TGGPAYGPSSDPstASETESEK | S,T,S/T/Y | 13,14,NA | S452,T453, NA | 0.493 | 0.993 |
| DPDSNPYSLLDTSEPEPPVDsEPGEPPPASAR | S | 21 | S534 | 0.555 | 0.365 |
| RTGGPAYGPSsDPstASETESEK | S,S,T | 11,14,15 | S449, S452, T453 | 0.619 | 0.556 |
| AGPGDRDPPsRGEESR | S | 10 | S477 | 0.674 | 0.453 |
| AGYttDESSSSSLHTTR | T, T | 4, 5 | T412, T413 | 0.91 | 0.0541 |
| DPDSNPYSLLDtSEPEPPVDsEPGEPPPASAR | T, S | 12, 21 | T525, S534 | 0.923 | 0.0166 |
| RTGGPAYGPSSDPStAsETESEK | T, S | 15,17 | T453, S455 | 1.13 | 0.0116 |
| AGYTtDESSSSSLHTTR | T | 5 | T413 | 1.19 | 0.0326 |
| **10µM SRPKIN-1 vs DMSO** |  |  |  |  |  |
| **Phosphopeptides** | **residue** | **position** | **P-site** | **LogFC** | **FDR** |
| GNRTDGsIsGDRQPVTVADYISR | S,S | 7,9 | S602, S604 | -2.37 | 0.0000168 |
| TDGsIsGDRQPVTVADYISR | S,S | 4,6 | S602, S604 | -1.53 | 0.0000797 |
| TDGSIsGDRQPVTVADYISR | S | 6 | S604 | -0.738 | 0.62 |
| TGGPAYGPSSDPSTAsETESEKR | S | 16 | S455 | -0.263 | 1 |
| GGLAsGGDVEPGLPVEVR | S | 5 | S6 | 0.016 | 1 |
| GNRtDGsIsGDRQPVTVADYISR | T,S,S | 4,7,9 | T599, S602, S604 | 0.0665 | 1 |
| RTGGPAYGPSSDPSTASETESEKR | T/S/Y | NA | Unspecified | 0.0881 | 1 |
| TGGPAYGPSSDPSTAsETESEK | S | 16 | S455 | 0.111 | 1 |
| GNRTDGsISGDRQPVTVADYISR | S | 9 | S602 | 0.19 | 1 |
| GPSENGELsAPLELGSLVNGVS | S | 9 | S660 | 0.286 | 1 |
| AsLLGDMHFR | S | 2 | S192 | 0.319 | 1 |
| TGGPAYGPSSDPStAsETESEK | S | 14, 16 | T453, S455 | 0.453 | 1 |
| TGGPAYGPSSDPstASETESEK | S,T,S/T/Y | 13,14,NA | S452, T453, NA | 0.457 | 0.885 |
| YNsSSISSVLK | S | 3 | S505 | 0.527 | 0.711 |
| RTGGPAYGPSsDPstASETESEK | S,S,T | 11,14,15 | S449, S452, T453 | 0.543 | 0.715 |
| DPDSNPYSLLDTSEPEPPVDsEPGEPPPASAR | S | 21 | S534 | 0.556 | 0.29 |
| AGPGDRDPPsRGEESR | S | 10 | S477 | 0.728 | 0.244 |
| AGYttDESSSSSLHTTR | T,T | 4,5 | T412, T413 | 0.908 | 0.0429 |
| RTGGPAYGPSSDPStAsETESEK | T,S | 15,17 | T453, S455 | 1.04 | 0.0172 |
| DPDSNPYSLLDtSEPEPPVDsEPGEPPPASAR | T,S | 12,21 | T525, S534 | 1.07 | 0.00376 |
| AGYTtDESSSSSLHTTR | T | 5 | T413 | 1.25 | 0.0172 |

These data prompted us to investigate whether SRPK regulates phosphorylation of the other members of the Fragile-X Related family, FMRP and FXR1. Inspection of our phosphoproteomic data indicates that while several FMRP and FXR1 phosphopeptides are detected and quantified in the analysis, no identified FMRP phosphopeptides are significantly changed in abundance by SRPK activity, and only FXR1 S643 shows significant upregulation (Table 2). These data therefore suggest that SRPK preferentially regulates phosphorylation of FXR2 over other members of the Fragile-X Related protein family.

**Table 2.** List of all FXR1/FMRP phosphopeptides detected by global phosphoproteomics. Differential expression (DE) of phosphopeptides between control (DMSO) and SRPK inhibitor (SRPKIN-1) is represented as Log2FC. Negative Log2FC indicates decreased abundance and positive Log2FC indicates increased abundance upon SRPK inhibition. Phosphopeptides were considered significantly changed if FDR < 0.05 % (5%). Identified phosphorylation sites (p-site) are denoted by lower case eg. ‘s’ within phopshopeptides. P-site position on the protein, Log2FC and FDR are shown in the table.

| **Fragile X-Related Protein 1 (FXR1) - Q61584** |  |  |  |  |  |
| **Phosphopeptides** | **residue** | **position** | **site** | **LogFC** | **FDR** |
|---|---|---|---|---|---|
| SSISSVLK | S | N/A |  | -0.266 | 1 |
| AINGPtSAsGDEIPK | T,S | 6,9 | T640, S643 | 0.113 | 1 |
| AINGPTsAsGDEIPKLPR | S,S | 7,9 | S641, S643 | 0.438 | 1 |
| DPDSNPYSLLDNTESDQTADTDASESHHSTNR | S/T/Y | NA |  | 0.446 | 1 |
| GYAtDESTVSSVQGSR | T | 4 | T398 | 0.475 | 0.985 |
| RGPNYTSGYGTNSELsNPsETESER | S,S | 16,19 | S435, S438 | 0.6 | 0.664 |
| DPDSNPYsLLDNTESDQTADTDASESHHSTNRR | S,T/S/Y | 8,NA | S507 | 0.58 | 0.286 |
| RGPNYTSGYGTNSELsNPSETESER | S | 16 | S438 | 0.752 | 0.56 |
| RGPNYTSGYGTNSELsNPSETESERK | S | 16 | S438 | 0.865 | 0.231 |
| DPDSNPYSLLDNtEsDQTADTDASESHHSTNR | T,S | 13,15 | S512, T514 | 0.807 | 0.752 |
| AINGPTSAsGDEIPK | S | 9 | S643 | 1.17 | 0.00109 |
| AINGPTSAsGDEIPKLPR | S | 9 | S643 | 1.31 | 0.000643 |
| **Fragile X Messenger Ribonucleoprotein Protein (FMRP) - P35922** |  |  |  |  |  |
| Phosphopeptides | residue | position | site | LogFC | FDR |
| GYVtDDGQGMGR | T | 4 | T462 | 0.119 | 1 |
| EKPDsVDGLQPLVNGVP | S | 5 | S602 | 0.14 | 1 |
| GYVtDDGQGMGR | T | 4 | T462 | 0.32 | 1 |

### SRPK activity is required for Fragile X-Related (FXR)2 phosphorylation at S602/S604

We first sought to validate the role of SRPK in regulating FXR2 phosphorylation at S602/S604, which is within the C-terminal intrinsically disordered region (IDR; Fig. 1D). Therefore, we raised a phospho-specific antibody to FXR2 phospho-S602/S604 to easily and robustly monitor FXR2 S602/S604 phosphorylation. We then generated *Fxr2*^−/−^ mESCs (Fig. S1) to interrogate antibody specificity. By comparing *Fxr2*^+/+^ and *Fxr2*^−/−^ mESCs, we show by immunoblotting that FXR2 S602/S604 is phosphorylated in a manner that is sensitive to SRPK inhibition (Fig. 1E), confirming our phosphoproteomic results.

In our phosphoproteomics analysis, multiple FXR2 phosphopeptides are identified as significantly increased or decreased in abundance following SRPK inhibition (Fig. 1A-C; Table 1). Therefore, we employed Phos-tag SDS-PAGE analysis, to visualise distinct FXR2 phosphorylated species. In mESCs, FXR2 migrates as two major species on Phos-tag (Fig. 1F). However, SRPK inhibition leads to appearance of less phosphorylated FXR2 species (Fig. 1F), even at concentrations of SRPKIN-1 down to 1 μM, indicating that SRPK are major kinases driving FXR2 phosphorylation. Taken together, these results indicate that SRPK activity modulates FXR2 phosphorylation at S602/S604, but may also regulate FXR2 phosphorylation at motifs other than S602/S604.

### Identification of SRPK-dependent FXR2 phosphorylation motifs

To explore the possibility that FXR2 may be phosphorylated by SRPK at residues in addition to S602/S604, we performed targeted phosphoproteomics to directly map all FXR2 phosphorylation sites that are sensitive to SRPK inhibition in mESCs. Following HA-FXR2 expression, mESCs were treated with SRPKIN-1 and FXR2 immunoprecipitated, analysed by SDS-PAGE and Coomassie staining, and excised for LC-MS-MS (Fig. 2A; Fig. S2A). From 4 biological replicates, 38 phosphopeptides were identified, comprising a total of 28 high confidence phosphorylation sites (phosphoRS site probability >90% by Proteome Discoverer PhosphoRS3.1). A summary of all phosphopeptides identified is provided, along with FXR2 sequence coverage from each biological replicate (Table 3).

**Figure 2:**
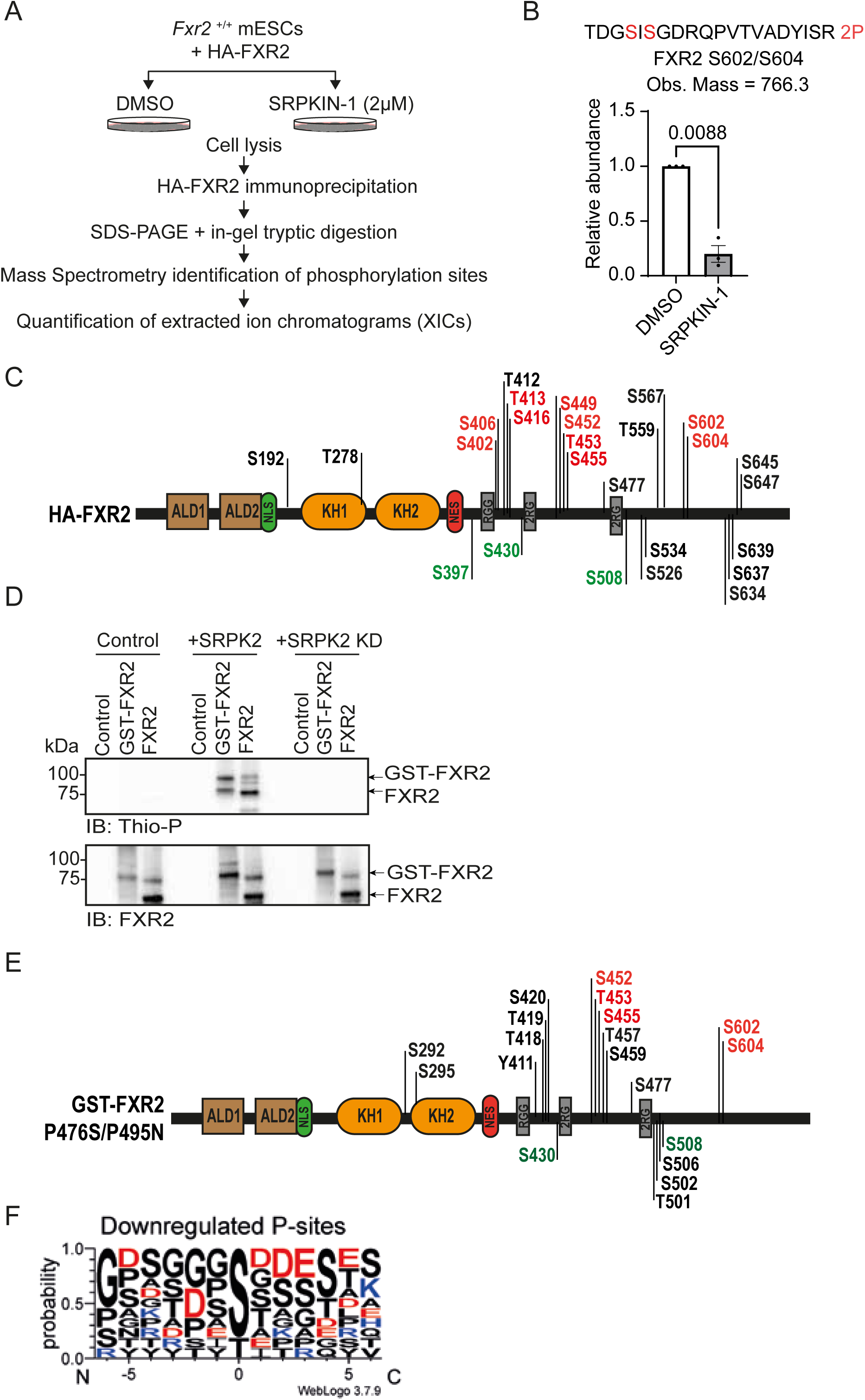
Mass Spectrometry identifies direct SRPK phosphorylation sites on the FXR2 C-terminus. (A) Targeted phosphoproteomic workflow; *Fxr2^+/+^* mESCs were transfected with HA-FXR2 and treated with DMSO or 2 µM SRPKIN-1, followed by anti-HA immunoprecipitation of HA-FXR2, SDS-PAGE and analysis of Coomassie stained HA-FXR2 bands by LC-MS/MS. (B) Statistical analysis of Extracted Ion Chromatogram (XIC) values for abundance of FXR2 S602/604 phosphopeptide following DMSO and SRPKIN-1 treatment. Data are presented as mean ± standard error (SEM). Statistical significance was determined by paired T-test. (C) Positions of all FXR2 phosphorylation sites identified, with those that are significantly decreased in abundance following SRPK inhibition shown in red and those that are gained shown in green. ALD = Agenet-like domain, NLS = Nuclear localisation signal, KH = K-homology domain, RGG/2RG = predicted RGG/2RG box RNA binding motifs. (D) Active human GST-SRPK2 and kinase inactive GST-SRPK2 D541A were incubated with GST-FXR2 or untagged FXR2 in an in vitro thiophosphate kinase assay and analysed by immunoblotting (IB) for anti-Thiophosphate (Thio-P) and anti-GST. Predicted full-length GST-FXR2 (101 kDa) and untagged FXR2 (74 kDa) bands are indicated. (E) Positions of SRPK phosphorylation sites identified on FXR2 *in vitro*. (F) Motif analysis of all identified SRPK-dependent phosphorylation sites on FXR2. The X-axis is the amino acid position relative to the identified phosphorylation site (0 position). The height of symbols within the stack indicates the relative frequency of each amino acid at that position.

**Table 3.** Summary of HA-FXR2 phosphorylation sites detected in mESCs. All confidently assigned phosphopeptides with identified phosphorylation sites based on Mascot Delta Score and PhosphoRS3.1 are presented. Variants of similar phosphopeptides are grouped together. Phosphorylation site is denoted by lower case ‘s/t’ in red. Identification of the phosphorylation site in each biological replicate is represented by tick or not. Only phosphopeptides that were identified in at least two biological replicates were used for further analysis. Proximity to Arginine (Arg/R) is annotated based on position relative to the identified phosphorylation site.

| Biol.rep |  | N1 |  | N2 |  | N3 |  | N4 |  | Total |  | Arg (R) position |
| SRPKIN-1 ( 2µM) |  | - | + | - | + | - | + | - | + | - | + |  |
| HA-FXR2 coverage (%) |  | 61 | 76 | 92 | 92 | 74 | 85 | 84 | 84 |  |  |  |
| **Peptide seq.** | **P-Site** |  |  |  |  |  |  |  |  |  |  |  |
|---|---|---|---|---|---|---|---|---|---|---|---|---|
| AsLLGDMHFR, RAsLLGDMHFR | S192 |  |  | ✓ | ✓ |  | ✓ | ✓ | ✓ | 2 | 3 | -2 |
| IYGEtPEACR | T278 |  | ✓ | ✓ | ✓ |  | ✓ | ✓ | ✓ | 2 | 4 | -5, 5 |
| QIGLGFRPPGsGR | S397 |  | ✓ |  | ✓ |  | ✓ | ✓ | ✓ | 1 | 4 | -4, 2* |
| GGsGGGSDKAGYTTDESSSSSLHTTR, GGSGGGsDKAGYTTDESSSSSLHTTR, GGsGGGSDKAGYTtDESSSSSLHTTR, AGYtTDESSSSSLHTTR, AGYTtDESSSSSLHTTR, AGYTtDEsSSSSLHTTR, | S402 |  |  | ✓ | ✓ |  | ✓ | ✓ | ✓ | 2 | 3 | -3 |
|  | S406 |  |  | ✓ | ✓ |  | ✓ | ✓ | ✓ | 2 | 3 | N/A |
|  | T412 |  | ✓ | ✓ | ✓ |  | ✓ | ✓ | ✓ | 2 | 4 | N/A |
|  | T413 | ✓ | ✓ | ✓ | ✓ | ✓ | ✓ | ✓ | ✓ | 0 | 3 | N/A |
|  | S416 | ✓ |  | ✓ | ✓ |  | ✓ | ✓ | ✓ | 3 | 3 | N/A |
| TYGGsYGGR | S430 |  | ✓ |  | ✓ | ✓ | ✓ |  |  | 1 | 3 | -5, 4 |
| TGGPAYGPSsDPSTASETESEKR, TGGPAYGPSSDPsTASETESEK, TGGPAYGPSSDPStAsETESEKR, RTGGPAYGPSSDPSTAsETESEKR, TGGPAYGPSSDPSTAsETESEKREESNR, TGGPAYGPSSDPstAsETESEK | S449 | ✓ |  | ✓ |  |  |  | ✓ |  | 0 | 2 | N/A |
|  | S452 |  |  | ✓ |  | ✓ |  |  |  | 2 | 0 | N/A |
|  | T453 |  |  | ✓ | ✓ | ✓ | ✓ | ✓ | ✓ | 3 | 3 | N/A |
|  | S455 | ✓ | ✓ | ✓ | ✓ | ✓ | ✓ | ✓ | ✓ | 4 | 4 | N/A |
| AGPGDRDPP**s**RGEESR | S477 |  |  | ✓ | ✓ |  | ✓ | ✓ | ✓ | 2 | 3 | -4, 1* |
| YNSSsISSVLK | S508 |  |  |  |  |  | ✓ |  | ✓ | 0 | 2 | -5 |
| DPDSNPYSLLDTsEPEPPVDSEPGEPPPASA<br>DPDSNPYSLLDTsEPEPPVDsEPGEPPPASAR<br>DPDSNPYSLLDTSEPEPPVDsEPGEPPPASAR | S526 |  |  | ✓ | ✓ |  | ✓ | ✓ | ✓ |  |  | N/A |
|  | S534 |  |  | ✓ | ✓ |  | ✓ | ✓ | ✓ |  |  | N/A |
| RR**t**DEDR | T554 |  |  |  |  |  | ✓ | ✓ | ✓ | 1 | 2 | -1, 4 |
| tVMDGGLESDGPNMTENGLEDESRPQR<br>tVMDGGLEsDGPNMTENGLEDESRPQR<br>TVMDGGLEsDGPNMTENGLEDESR, TVMDGGLEsDGPNMtENGLEDESRPQR | T559 | ✓ | ✓ | ✓ | ✓ | ✓ | ✓ | ✓ | ✓ | 4 | 4 | -1 |
|  | S567 | ✓ | ✓ | ✓ | ✓ | ✓ | ✓ | ✓ | ✓ | 4 | 4 | N/A |
|  | T573 |  |  |  | ✓ |  |  | ✓ | ✓ | 1 | 2 | N/A |
| TDGsISGDR, TDGsIsGDR, TDGsISGDRQPVTVADYISR, TDGSIsGDRQPVTVADYISR, TDGsIsGDRQPVTVADYISR | S602 | ✓ | ✓ | ✓ | ✓ | ✓ | ✓ | ✓ | ✓ | 4 | 4 | -4* |
|  | S604 | ✓ | ✓ | ✓ | ✓ | ✓ | ✓ | ✓ | ✓ | 4 | 4 | 4 |
| TKPsEDSLSGQK, TKPSEDsLSGQKGDSVSK, TKPSEDSLsGQKGDSVSK, TKPSEDSLsGQK, TKPSEDSLSGQKGDsVSK, TKPSEDSLSGQKGDSVsK | S634 |  |  | ✓ |  |  |  |  | ✓ | 1 | 1 | -4 |
|  | S637 |  |  | ✓ | ✓ |  |  |  | ✓ | 1 | 2 | N/A |
|  | S639 |  | ✓ | ✓ | ✓ |  | ✓ |  |  | 1 | 3 | N/A |
|  | S645 |  |  |  |  |  | ✓ |  | ✓ | 0 | 2 | N/A |
|  | S647 |  |  | ✓ | ✓ | ✓ | ✓ | ✓ | ✓ | 3 | 3 | N/A |

We next sought to quantify relative FXR2 phosphopeptide abundance in the presence or absence of SRPKIN-1, to pinpoint phosphorylation sites that are regulated by SRPK activity. Phosphopeptides including the FXR2 S602/S604 motif, which is identified in our global phosphoproteomic screen (Fig. 1A), are significantly reduced in abundance following SRPKIN-1 treatment (Fig. 2B). Phosphopeptides comprising another 8 FXR2 phosphorylation motifs are significantly reduced in abundance or lost following SRPKIN-1 treatment (S402, S406, T413, S416, S449, S452, T453 and S455) (Fig. 2C; Fig. S2B; Table 3). Interestingly, SRPK-sensitive phosphorylation motifs mostly lie in the FXR2 C-terminal intrinsically disordered region (Fig. 2C), which in the Fragile-X Related protein family is implicated in mediating RNA binding (Adinolfi et al., 1999; Maurin et al., 2015; Scarpitti et al., 2022), protein:protein interactions (Dictenberg et al., 2008; Menon et al., 2004; Taha et al., 2021), and formation of RNA condensates e.g. stress or Fragile-X granules (Akins et al., 2017, 2012; Gareau et al., 2013; Stackpole et al., 2019; Tsang et al., 2019).

### SRPK directly phosphorylates the FXR2 C-terminal intrinsically disordered region

To test whether FXR2 is a direct substrate of SRPK, we purified from *E. coli* recombinant GST-tagged mouse FXR2 protein, in which two Pro residues are mutated to increase solubility (P476S/P495N) (Edwards et al., 2020). The GST tag was either retained or cleaved using Precission protease (Fig. S2C). We then employed a thio-phosphorylation assay, which, instead of regular ATP, uses ATPγS and click-chemistry to visualise substrate thio-phosphorylation by immunoblotting (Jeong and Nikiforov, 2018). Consistent with our targeted phosphoproteomic identification of SRPKIN-1 sensitive phosphorylation sites in mESCs, SRPK2 specifically phosphorylates both GST-tagged and untagged FXR2 in vitro (Fig. 2D). Furthermore, phosphorylation of GST-FXR2 and untagged FXR2 is dependent on SRPK2 kinase activity, as catalytically inactive SRPK2 D541A is unable to phosphorylate either of the FXR2 proteins (Fig. 2D).

Having shown that SRPK2 can directly phosphorylate recombinant FXR2 in vitro, we next sought to identify the specific phosphorylation sites. We again performed targeted phosphopeptide mapping, this time on GST-FXR2 and untagged FXR2 following phosphorylation by SRPK2 *in vitro*. Following these kinase reactions, FXR2 was analysed by SDS-PAGE and Coomassie staining and excised for LC-MS. 11 phosphopeptides comprising a total of 20 phosphorylation sites, 19 of which phosphorylated Ser/Thr, were identified from GST-FXR2 and untagged FXR2. A summary of all phosphopeptides identified is provided (Fig. 2E, Table 4). Furthermore, many of the direct SRPK phosphorylation sites identified on recombinant FXR2 correspond to FXR2 phosphorylation motifs identified as regulated by SRPK activity in mESCs (Fig. 2C).

**Table 4.** Summary of FXR2 phosphopeptides identified following SRPK phosphorylation in vitro. List of phosphopeptides that were identified by Mass Spectrometry following *in vitro* phosphorylation of GST-FXR2 P476S/P495N or untagged FXR2 P476S/P495N by SRPK2. Detected phosphopeptides, with phosphorylated site probability calculated using Proteome Discoverer 1.4-SP1 – PhosphoRS3 presented. High confidence phosphorylation sites are marked with (*).

| **Phosphopeptide** | **P-site** | **ptmRS: Best Site Probabilities** |
|---|---|---|
| SYLEFsEDsVQVPR | S292, S295 | pS49.39% ; pS6: 49.39% |
| AGyTTDESSSSSLHTTR | Y411 | pY3: 99.99% |
| AGYTTDESSsSSLHTTR | S418, S419, S420 | pS8: 33.16% ; pS9: 33.16%; S10: 33.16% |
| AGYTTDESSSSsLHTTR | S420 * | pS11: 50%; pS12: 50% |
| TYGGsYGGR | S430 * | pS5:100% |
| TGGPAYGPSSDPsTASETESEKR | S452 | pS13: 91.69% |
| TGGPAYGPSSDPSTASETEsEKREESNR | S452, T453, S455, T457 | S13: 24.9%; pT14: 24.9%; pS16: 24.9 %; pT18: 24.9% |
| TGGPAYGPSSDPSTASETEsEKREESNR | S459* | pS26: 97.51% |
| AGPGDRDPSsRGEESR | S477 | pS9: 98.03% |
| AGPGDRDPsSR | S477 | pS9: 98.01% |
| GRGPNPVPRPTsR | T501, S502 | pT11: 50%; pS12: 50% |
| YNsSSISSVLK | S506 * | pS3: 99.99% |
| YNSSsISSVLK | S508 * | pS5: 99.99% |
| TDGsISGDR | S602 | pS4: 100% |
| TDGsISGDRQPVTVADYISR | S602 * | pS4: 100% |
| TDGsIsGDRQPVTVADYISR | S602, S604* | pS4: 100%; pS6: 100% |

### Identifying direct SRPK phosphorylation sites on FXR2 *in vivo*

We further analysed the SRPK-dependent phosphorylation motifs identified on FXR2 *in vivo* using WebLogo (https://weblogo.threeplusone.com/) to visualise motif enrichment around the identified phosphorylation sites (Fig. 2F). Interestingly, only FXR2 S402 and S602/S604 motifs correspond to the reported SRPK motif preference of basic residues (particularly Arg) in the vicinity of phospho-Ser (Johnson et al., 2023; Yaron et al., 2022). Interestingly, several phosphorylation sites in this motif have an acidic residue (Asp or Glu) C-terminal to the phospho-Ser/Thr,which is characteristic of acidophilic kinases such as Casein Kinase 2 (CK2) and Polo-like kinases (PLKs) (Cesaro et al., 2023; Johnson et al., 2023; Litchfield, 2003). In summary, we provide multiple lines of evidence that SRPK directly phosphorylates FXR2 at S602/S604 *in vitro* and *in vivo*. However, our data also suggest that SRPK may indirectly regulate wider phosphorylation of the FXR2 C-terminal region, including many sites that do not reside in a consensus motif for direct SRPK phosphorylation.

### Defining the FXR2 protein:protein interaction landscape

We next sought to dissect functions of SRPK-dependent regulation of FXR2 phosphorylation. Previous studies have indicated that phosphorylation of Fragile-X Related proteins within the C-terminal intrinsically disordered region (IDR) may modulate protein:protein and protein:RNA interactions (Adinolfi et al., 1999; Dictenberg et al., 2008; Maurin et al., 2015; Menon et al., 2004; Scarpitti et al., 2022; Taha et al., 2021). Thus, we addressed the impact of SRPK phosphorylation on FXR2 protein:protein interactions using affinity purification followed by mass spectrometry (AP-MS). HA-FXR2 was re-introduced at close to endogenous level in *Fxr2*^−/−^ mESCs using the PiggyBac transposon system (Fig. S3A). We then treated cells with either vehicle (DMSO) or SRPKIN-1 (2 μM for 4 h) and purified HA-FXR2 complexes in the presence or absence of SRPK kinase activity across 6 biological replicates. Each sample was quality controlled for inhibition of FXR2 S602/S604 phosphorylation and HA-FXR2 capture (Fig. S3B). FXR2 interacting protein abundance was quantitatively analysed across control and SRPKIN-1 treated samples by data-independent acquisition (DIA) mass spectrometry (Fig. 3A).

**Figure 3:**
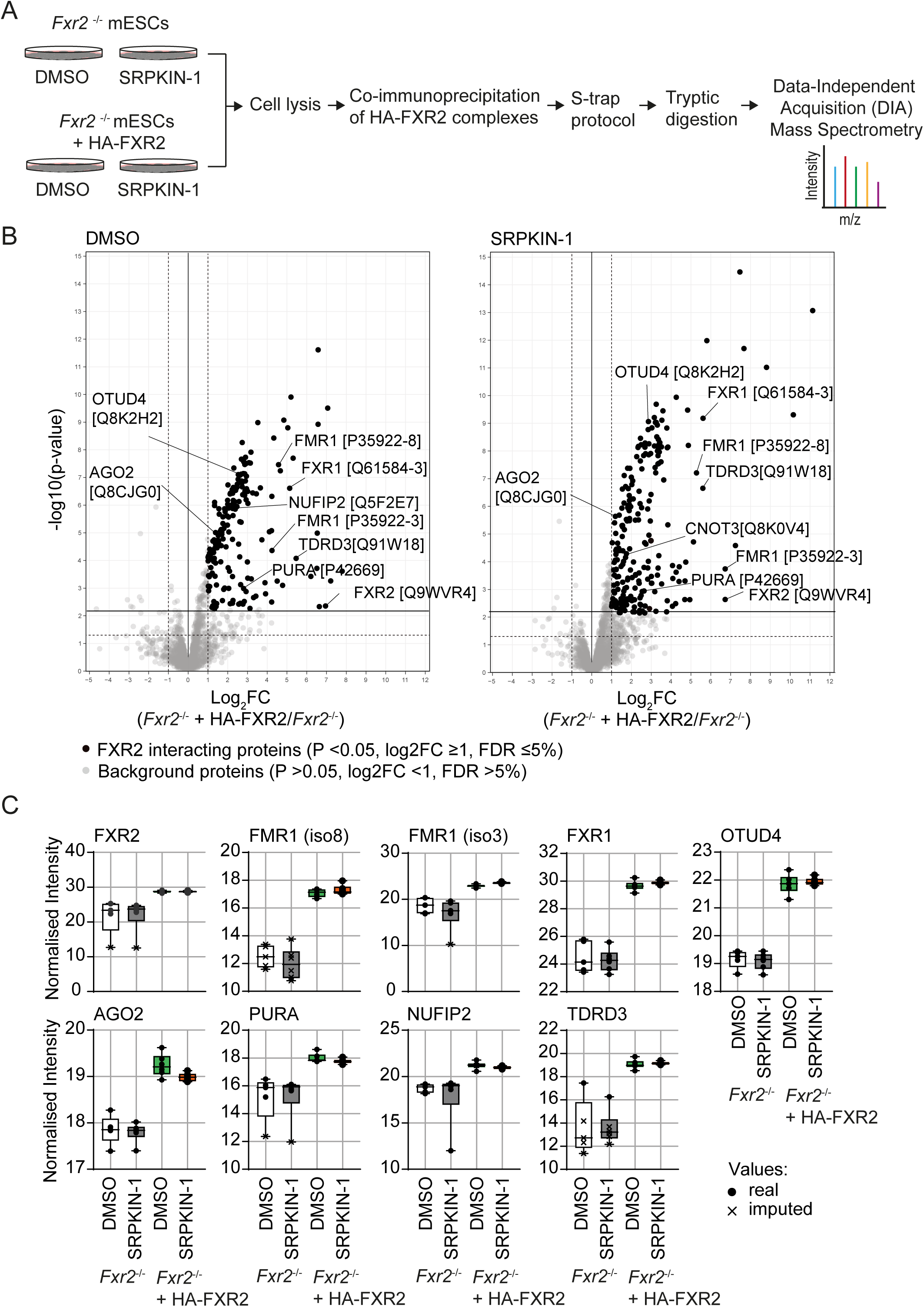
Defining the FXR2 protein:protein interaction landscape by AP-MS. (A) Affinity-purification mass spectrometry (AP-MS) workflow; *Fxr2^−/−^* mESCs or those stably expressing HA-FXR2 were treated with DMSO or 2µM SRPKIN-1 for 4 h, followed by anti-HA immunoprecipitation of HA-FXR2. HA-FXR2 complexes were eluted, trypsin digested and analysed by data independent acquisition (DIA) mass spectrometry to identify FXR2 interacting proteins. (B) Volcano plots showing differential protein enrichment in HA immunoprecipitates from control *Fxr2^−/−^* mESCs compared to *Fxr2^−/−^* mESCs stably expressing HA-FXR2 following treatment with DMSO (left) or 2 µM SRPKIN-1 (right). The Y-axis value above the dotted horizontal line represent p.value < 0.05, values above bold horizontal line corresponds to False Discovery Rate (FDR) <5%, log_2_ FC represents the fold change in abundance; positive log_2_ FC values indicate enrichment in HA-FXR2 compared to control, with those that are significantly increased in abundance shown in black. Examples of known FXR2 interacting proteins are indicated. (C) Box plots representing normalised intensity of known FXR2 interacting proteins across all conditions. Imputed data points are represented as ‘x’.

First, proteins that consistently and specifically interact with HA-FXR2 were identified in control and SRPKIN-1 treated samples (Fig. 3B). Specific FXR2 interaction partners were defined as those whose normalised relative abundance values are at least 2-fold (1 log_2_ fold change) increased in HA-FXR2-expressing cells, compared to control parental *Fxr2*^−/−^ mESCs (p-value < 0.05 and <5% false discovery rate (FDR)). As expected, previously reported FXR2 interaction partners including FMR1, FXR1 (Schenck et al., 2001; Tamanini et al., 1999; Zhang et al., 1995), TDRD3 (Linder et al., 2008), PURA, AGO2 (https://string-db.org/), OTUD4 and CNOT3 (https://thebiogrid.org/) were identified as specific FXR2 interacting proteins (Fig. 3B), providing proof-of-principle for our approach. Inspection of normalised relative abundance values confirms that these proteins are specifically enriched in HA-FXR2 immunoprecipitates from control and SRPKIN-1 treated samples (Fig. 3C). Furthermore, of 251 proteins identified as specific FXR2 interactors in either control or SRPK inhibitor treated conditions, the majority (140 proteins; >55%) were identified as a specific FXR2 interactor in both conditions (Fig. S3C).

The dataset of 251 specific FXR2 interacting proteins identified in our analysis was next interrogated for functional enrichment. STRING analysis shows that FXR2 is embedded in a protein:protein interaction network that includes ribosomal proteins (Ban et al., 2014) and translation initiation factors (Des Georges et al., 2015; Shuvalova et al., 2025), multienzyme aminoacyl-tRNA complexes (Kroupova et al., 2021; Kyriacou and Deutscher, 2008), CCR4-NOT complex (Hagkarim and Grand, 2020) and RNA-induced silencing complex (RISC) (Iwakawa and Tomari, 2022) (Fig. 4). Furthermore, functional annotation analysis showed the FXR2 interactome is enriched in proteins relating to transcription (18.3% of all specific FXR2-interacting proteins), translation (10%), protein biosynthesis (8.5%), RNA-mediated silencing (4.9%) and mRNA transport (4.1%), whereas molecular functions shows enrichment in RBP (30.5%), ribonucleoproteins (19.1%), ribosomal proteins (22%), transcriptional activators (8.9%), repressors (8.1%) and initiation factors (6.1%) suggesting strong involvement of FXR2 interacting partners in gene regulation at post-transcriptional and post-translational level (Fig. S4). These data provide important benchmarking that validates our approach to interrogate the FXR2 interactome.

**Figure 4.**
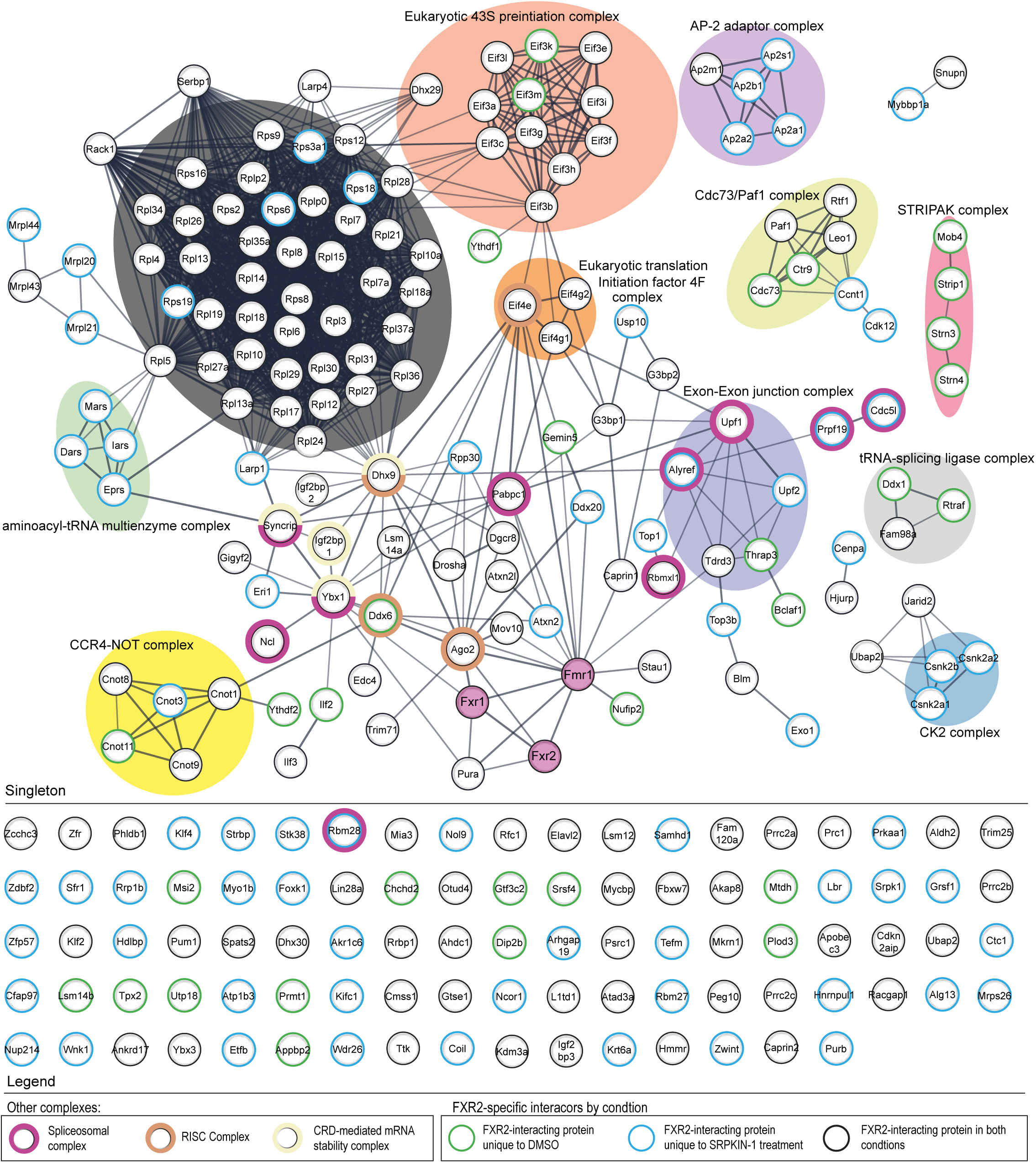
FXR2-protein interaction network map. Protein:protein interaction map of proteins identified as specific HA-FXR2 interacting proteins in either DMSO or SRPKIN-1 treated mESCs. The resulting FXR2 interactome was analysed with String v12 and visualised on Cytoscape. High confidence protein interactions with interaction score ≥ 0.7 are presented. Protein complexes are indicated, interaction with multiple complexes is represented by colour donut. Proteins without high confidence STRING interactions within the FXR2 interactome dataset are listed as ‘Singleton’. Nodes outlined in green represents specific FXR2 interacting proteins identified in DMSO, those in blue represents specific FXR2 interacting proteins identified in SRPKIN-1 and those in black represent specific FXR2 interacting proteins identified in both conditions. FXRP family is highlighted in purple.

### SRPK phosphorylation modulates FXR2 interaction with signalling complexes

We then exploited FXR2 interactome data to determine how SRPK phosphorylation modulates FXR2 protein:protein interactions. To this end, we quantitatively interrogated the impact of SRPK activity on FXR2 interactome dynamics. As expected, the majority of FXR2 interacting proteins are not significantly changed by SRPKIN-1 treatment (Fig. 5A – specific FXR2 interacting proteins highlighted in black). These include previously reported FXR2 interactors such as FMR1, FXR1, AGO2, PURA, and TDRD3 and the majority of FXR2 interacting ribosomal proteins and translational regulators (Fig. 4). However, interaction of FXR2 with a small sub-set of proteins is significantly modulated by SRPK phosphorylation (Fig. 5A). Indeed, 5 FXR2 interacting proteins exhibit significantly reduced FXR2 interaction following SRPKIN-1 treatment, while 6 proteins exhibit increased interaction (Fig. 5A). Inspection of normalised intensity values confirms that these proteins are specifically enriched only in respective HA-FXR2 immunoprecipitates, and not in control immunoprecipitates from FXR2-deficient mESCs (Fig. S5). Interestingly, the proteins which interact with SRPK-phosphorylated FXR2 (Fig. 5A) include multiple components of the STRIPAK kinase/phosphatase complex (Fig. 5B) involved in Hippo signalling (Jeong et al., 2021), THRAP3 and BCALF1, which form two RNA-processing assemblies with distinct functions; a smaller splicing module THRAP3-ERH-BCLAF1 (TEB) complex (Shcherbakova et al., 2023) and a larger splicing-export coupling SNIP1/SkIP associated RNA-processing (SNARP) complex (Bracken et al., 2008), and UBA2PL, a master regulator of stress-induced granule nucleation (Asano-Inami et al., 2023; Liao et al., 2024; Riggs et al., 2024). The proteins which interact with FXR2 specifically when SRPK is inhibited (Fig. 5A) include multiple subunits of Casein Kinase (CK)2 (Fig. 5B) (Litchfield, 2003), an RNA-binding protein RBM27 involved in RNA decay (Chowdhury et al., 2024) and uncharacterized protein FLJ45252 homolog (Q6PIU9). These data therefore suggest that SRPK phosphorylation of FXR2 serves to control recruitment of further signalling components that may regulate FXR2 phosphorylation, including kinases and phosphatases.

**Figure 5:**
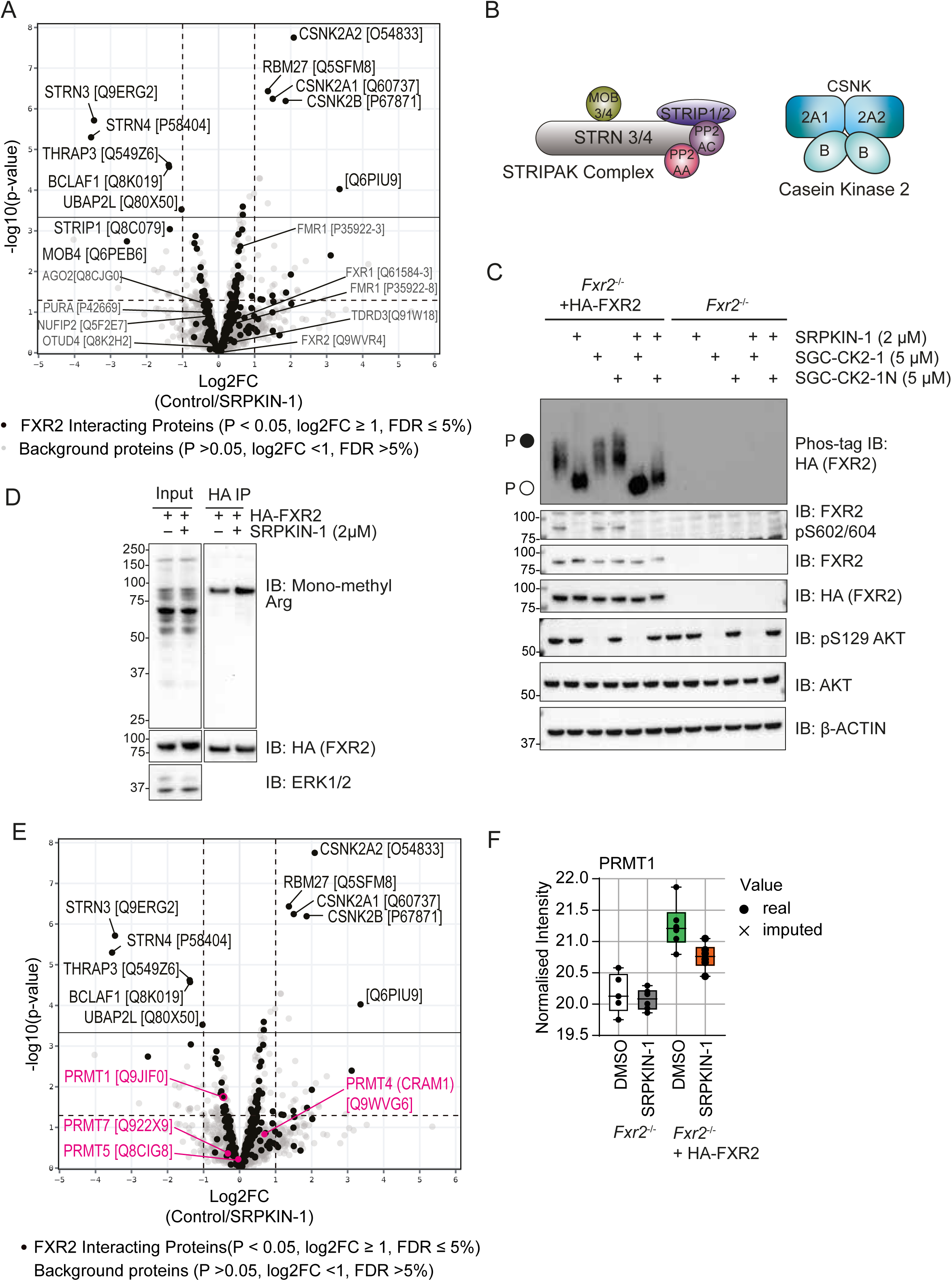
SRPK phosphorylation modulates interaction of FXR2 with signalling complexes including Casein Kinase 2 (CK2) (A) Volcano plot showing differential protein enrichment in HA-FXR2 immunoprecipitates from DMSO compared to 2 µM SRPKIN-1 treated cells. The Y-axis value above the dotted horizontal line represent p.value < 0.05, values above bold horizontal line corresponds to False Discovery Rate (FDR) <5%, log_2_ FC represents the fold change in abundance; positive log_2_ FC values indicate enrichment upon SRPK inhibition compared to control, negative log_2_ FC values indicate enrichment in control compared to SRPK inhibition. Specific FXR2 interacting proteins are indicated in black. In addition to proteins that are enriched in either control or SRPK inhibition conditions, examples of known FXR2 interacting proteins are also indicated. (B) Cartoon of STRIPAK and CK2 complexes, interaction of which with FXR2 are positively and negatively regulated by SRPK, respectively. (C) *Fxr2^−/−^* mESCs or *Fxr2^−/−^* mESCs stably expressing HA-FXR2 were treated with DMSO, 2 µM SRPKIN-1, 5 µM SGC-CK2-1, and 5 µM SGC-CK2-1N (inactive analogue of SGC-CK2-1) as indicated. HA (FXR2) was analysed by Phos-tag immunoblotting (IB), and HA (FXR2), FXR2 pS602/604, AKT pS129, and AKT were analysed by regular immunoblotting. β-actin is included as a loading control. Data are representative of 3 independent replicates. (D) *Fxr2^−/−^* mESCs transiently transfected with HA-FXR2 were treated with vehicle control or 2 µM SRPKIN-1, HA-FXR2 isolated by HA immunoprecipitation, and mono-methyl Arg and HA (FXR2) analysed by regular immunoblotting (IB). ERK1/2 is included as a loading control. (E) Volcano plot showing proteins enriched in association in HA-FXR2 immunoprecipitates from DMSO compared to 2 µM SRPKIN-1 treated cells. Specific FXR2 interacting proteins are indicated in black. Identified protein Arg methyltransferases are indicated. (F) Box plots representing normalised intensity of PRMT1. Imputed data are represented as ‘x’

### SRPK phosphorylation suppresses CK2 phosphorylation of FXR2

Our quantitative AP-MS data indicate that FXR2 phosphorylation by SRPK inhibits interaction with CK2. Therefore, we hypothesised that CK2 phosphorylates FXR2 only when SRPK is inhibited. To test this, we treated cells with the potent and selective CK2 inhibitor SGC-CK2-1 and inactive analogue SGC-CK2-1N (Wells et al., 2021), in the presence and absence of the SRPK inhibitor SRPKIN-1. As shown previously, SRPK inhibition leads to reduced FXR2 S602/S604 phosphorylation and increased mobility on Phos-tag SDS-PAGE (Fig. 5C). In contrast, treatment with SGC-CK2-1 alone has no impact on FXR2 phosphorylation, despite CK2 inhibition clearly suppressing Akt phosphorylation at S129, a known CK2 site (Borgo et al., 2019; Cesaro et al., 2023; Di Maira et al., 2005) (Fig. 5C). However, treatment with SGC-CK2-1, but not the inactive analogue SGC-CK2-1N, in the presence of SRPKIN-1 leads to increased mobility of FXR2 on Phos-tag SDS-PAGE (Fig. 5C). These data therefore suggest that SRPK phosphorylation of FXR2 suppresses CK2 recruitment, thereby preventing CK2 phosphorylation of FXR2. Furthermore, these data provide a potential explanation for why SRPK inhibition leads to increased phosphorylation of specific sites within the FXR2 C-terminal IDR, which was initially uncovered in our phosphoproteomic screen (Fig. 1A).

### SRPK phosphorylation suppresses FXR2 methylation

Our quantitative mass-spectrometry studies of FXR2 phosphorylation and interactome dynamics suggest that SRPK plays a key role in directly and indirectly modulating phosphorylation of the C-terminal IDR. Crosstalk between SRPK phosphorylation and methylation on RNA binding proteins in yeast and mammals has been documented (Lenard et al., 2021; Lukasiewicz et al., 2007a; D. L. Smith et al., 2020; Yun and Fu, 2000). Moreover, previous studies on other Fragile-X Related family members have suggested interplay between IDR phosphorylation and Arg methylation (Tsang et al., 2019). Therefore, we explored the role of SRPK in regulating FXR2 methylation. As predicted from previous global methylation mapping studies (https://www.phosphosite.org), Arg mono-methylated FXR2 is detected in FXR2 immunoprecipitates from mESCs (Fig. 5D). However, when cells are treated with SRPKIN-1, an increase in FXR2 mono-methylation is observed (Fig. 5D), indicating that SRPK activity leads to widespread modulation of FXR2 PTMs including phosphorylation and methylation.

Next, we sought to address the mechanism by which SRPK phosphorylation suppresses methylation. An obvious possibility is that SRPK phosphorylation of FXR2 prevents recruitment of an Arg methyltransferase (PRMT1 and 5), which are reported to methylate Fragile-X Related proteins (Blackwell et al., 2010a; Dolzhanskaya et al., 2006; Guo et al., 2014; Ong et al., 2004; Stetler et al., 2006a; Vijayakumar et al., 2024). Thus, we interrogated our cohort of 251 specific FXR2 interacting proteins for Arg methylation enzymes. The FXR2 interactome contains 1 Arg methyltransferase, PRMT1, although interaction with FXR2 is not significantly modified (log2FC = 0.48) by SRPK phosphorylation (Fig. 5E, Fig. 5F). Other detected Arg methyltransferases PRMT4, 5 & 7 do not specifically interact with FXR2 (Fig. 5E). Furthermore, a putative Arg demethylase JMJD6 (Chang et al., 2007; Gao et al., 2015a, 2015b; Lawrence et al., 2014; Liu et al., 2013) was not detected in the FXR2 specific interactome (Fig. 5E). Therefore, SRPK appears to modulate FXR2 methylation via a different mechanism, perhaps by protecting FXR2 C-terminal IDR methylation sites from methyltransferase activity (Leal et al., 2020; Lowe et al., 2024). In summary, we propose that SRPK governs a hierarchy of FXR2 PTMs in which phosphorylation by a basophilic kinase, SRPK, restricts both phosphorylation of FXR2 by an acidophilic kinase, CK2, and FXR2 methylation at RGG-box motifs.

### SRPK phosphorylation promotes FXR2 mRNA interaction

Post-translational modification of RNA binding proteins is implicated in modulation of RNA interaction, particularly modification of RGG/2RG-box RNA binding motifs. As many of the reported FXR2 phosphorylation and methylation sites that are regulated by SRPK are predicted to either flank or are integral to RGG/2RG-box RNA binding motifs, we therefore explored the impact of SRPK activity on FXR2 mRNA interaction.

To this end, we employed oligo-deoxythymidine oligo d(T)25 affinity purification to capture poly-adenylated mRNAs and associated RNA binding protein complexes from cells (Fig. 6A). As expected, FXR2 interacts with oligo d(T)25 resin in a manner that is abolished by treatment with RNase A/T, confirming that this assay specifically measures FXR2 interaction with mRNA-containing complexes (Fig. 6B). Furthermore, interaction of FXR2 with oligo d(T)25 is significantly suppressed by treatment with the SRPK inhibitor SRPKIN-1 (Fig. 6B), suggesting that SRPK phosphorylation of FXR2 promotes interaction with mRNAs. Consistent with the relative specificity of SRPK towards FXR2 compared to other Fragile-X Related proteins, this effect is specific to FXR2, as interaction of FXR1 with oligo d(T)25 is not obviously impacted by SRPK inhibition (Fig. 6B). Moreover, interaction of other mRNA binding proteins including poly-adenylation binding protein (PABP) with oligo d(T)25 is not affected by either SRPK inhibition or RNaseA/T treatment (Fig. 6C), because poly-adenylation binding proteins protect the mRNA tail from degradation by RNase. Thus, our data provide evidence that SRPK phosphorylation promotes FXR2 interaction with mRNA, presumably by modulating FXR2 C-terminal phosphorylation and methylation in the region of RGG/2RG-box RNA binding motifs.

**Figure 6:**
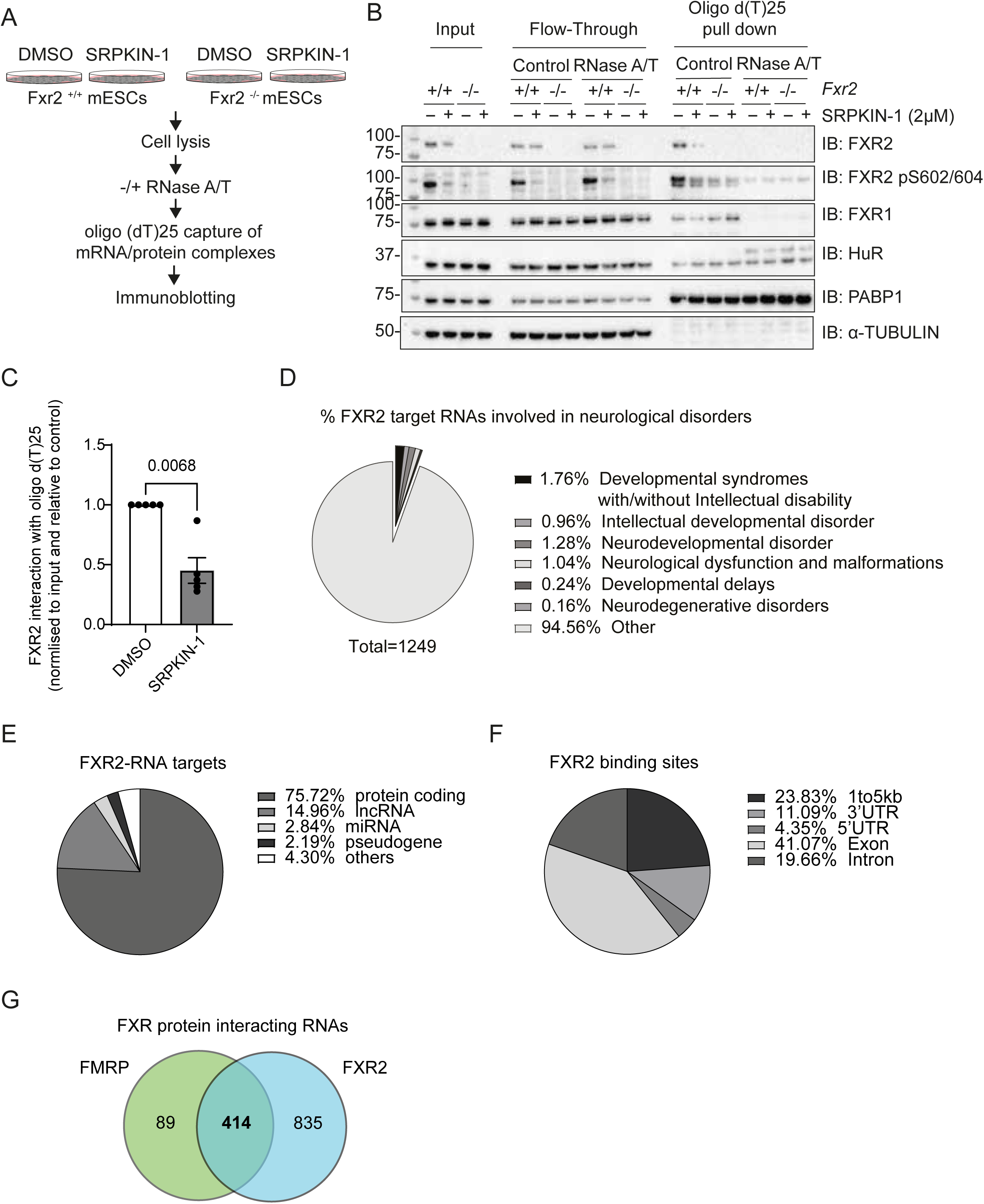
SRPK phosphorylation promotes FXR2 mRNA interaction. (A) Workflow for oligo-deoxythymidine 25 (oligo d(T)25) affinity purification to capture poly-adenylated mRNAs and associated RNA binding proteins (B) *Fxr2*^+/+^ and *Fxr2*^−/−^ mESCs were treated with DMSO or 2 µM SRPKIN-1, lysed and treated with RNaseA/T or not, then subjected to oligo d(T)25 affinity purification. Input, flow-through and oligo d(T)25 beads were analysed by immunoblotting (IB) for FXR2 phospho-S602/S604, total FXR2, FXR1, HuR, PABP1, and α-Tubulin. (C) Interaction of FXR2 from DMSO or 2 µM SRPKIN-1 treated cells with oligo d(T)25 was quantified, normalised to input and relative abundance to DMSO was calculated (n=5). Statistical significance was determined by paired T-test. (D) Published enhanced cross-linking and immunoprecipitation followed by next-generation sequencing (eCLIP-SEQ) datasets of FXR2 interacting RNAs in two different human cell lines (Van Nostrand et al., 2020, 2016) that are publicly available via ENCODE (https://www.encodeproject.org/) (Kagda et al., 2025) were interrogated to identify high-confidence RNAs that specifically interact with FXR2. High-confidence FXR2 interacting RNAs were interrogated for involvement in neurological disorders, of which 5.4% are implicated in human neurodevelopmental disorders and intellectual disability. (F) Preference of FXR2 binding region within RNA targets represented as percentage (%) calculated based on all annotated peaks. FXR2 can bind multiple regions of the same transcript. (G) Venn diagram of the overlap between FXR2 interacting RNAs and FMRP interacting RNAs from enhanced cross-linking and immunoprecipitation followed by next-generation sequencing (eCLIP-SEQ) datasets (Van Nostrand et al., 2020, 2016) (https://www.encodeproject.org/) (Kagda et al., 2025).

### Computational identification of high-confidence FXR2 mRNA interactions

Having shown that SRPK phosphorylation modulates FXR2 mRNA interaction, we next sought to identify specific mRNAs that might be affected. To this end, we exploited published Enhanced Cross-linking and Immunoprecipitation followed by next-generation Sequencing (eCLIP-seq) datasets from RNA-binding proteins including FXR2 (Van Nostrand et al., 2020, 2016) that are publicly available on the ENCODE repository (https://www.encodeproject.org/) (Kagda et al., 2025). These datasets identified 1249 high-confidence RNAs encoding 972 proteins that specifically interact with FXR2 in two different human cell lines (Fig. 6D). Of these, 68 are implicated in human neurodevelopmental disorders and intellectual disability (5.4% of total RNAs; Fig. 6E). As reported previously for FXR proteins (Anderson et al., 2016; Ascano et al., 2012; Brown et al., 2001; Darnell et al., 2011), FXR2 interacts primarily with specific regions of protein coding transcripts, including exons (41%), 1-5kb upstream of transcription start site (∼24%), introns (∼20%), 3‘ untranslated region (UTR, 11%) and 5’UTR (> 4%) (Fig. 6E, Fig. 6F). Furthermore, FXR2 interacting RNAs display significant overlap with those interacting with the Fragile-X Syndrome protein FMRP (Fig. 6G), further supporting the notion that FXR2 RNA targets play a key role in neurodevelopmental disorders. Taken together, these data indicate that SRPK phosphorylation modulates FXR2 interaction with mRNAs, including those that interact with FMRP and are implicated in human neurodevelopmental disorders.

### Hierarchical FXR2 phosphorylation by SRPK and CK2 during human neural differentiation

Fragile-X Related proteins play critical roles in neurons and the brain; therefore, we explored the role of SRPK and CK2 in phosphorylating FXR2 during human neural differentiation. To this end, we exploited human pluripotent stem cells (hiPSCs), which can be induced to differentiate to neuroepithelial cells (Day 6), neural progenitors (Day 12) and immature cortical neurons (Day 25; Fig. 7A). This is accompanied by suppression of pluripotency markers NANOG and OCT4, induction of neuroepithelial/neural progenitor markers SOX2 and PAX6, followed by neuronal markers TUJ1, TBR1, and FOXG1 (Fig. 7B). In hiPSC-derived immature cortical neurons, FXR2 S601/S603 (mouse S602/S604) phosphorylation is clearly detected (Fig. 7C). Interestingly, as neuronal differentiation progresses, FXR2 protein abundance increases, which is accompanied by increased FXR2 phospho-S601/S603 signal (Fig. 6C). Furthermore, in human immature cortical neurons, FXR2 S601/S603 phosphorylation is decreased by SRPK inhibition using SRPKIN-1 (Fig. 7D), similar to results obtained in mESCs (Fig. 1). Our results therefore confirm that FXR2 phosphorylation is modulated by SRPK in hiPSCs differentiated to immature human cortical neurons.

**Figure 7:**
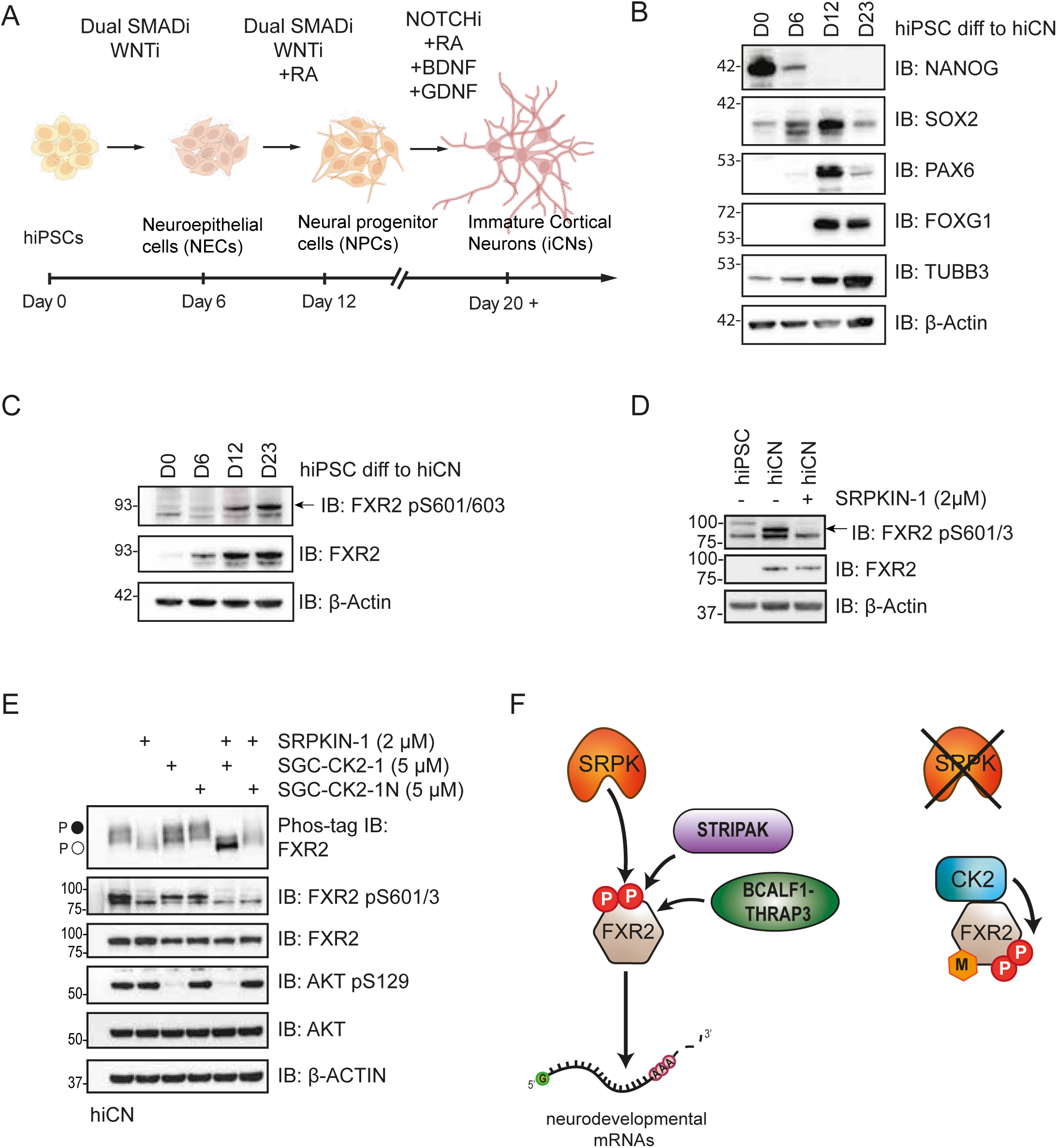
FXR2 phosphorylation dynamics during human neuronal differentiation. (A) Schematic of hiPSC-induced cortical neuron differentiation. The figure was generated using BioRender, and a similar version previously published in (Yang et al., 2025). (B) hiPSCs were differentiated into cortical neurons and samples collected at day 0 (hiPSCs), day 6 neuroepithelial-like cells (NECs), day 12 neural progenitor-like cells (NPCs), and day 20+ immature cortical neurons (iCNs). The following markers were analysed by immunoblotting (IB): pluripotency markers OCT4, NANOG and SOX2, neuroepithelial/neural progenitor markers SOX2 and PAX6, neuronal markers TUBB3, FOXG1 and TBR1. (C) hiPSCs were differentiated into immature cortical neurons and samples collected at day 0 (hiPSCs), day 6 (NECs), day 12 (NPCs), and day 23 (iCNs). FXR2 pS601/3 and FXR2 were analysed by immunoblotting (IB). β-ACTIN is included as a loading control. Data are representative of 4 independent experiments. (D) hiPSCs were differentiated into day 23 immature cortical neurons (iCNs), treated with the indicated concentrations of SRPKIN-1 for 4 h and FXR2 pS601/3 and FXR2 levels analysed by immunoblotting (IB). β-ACTIN is included as a loading control. Data are representative of 3 independent experiments. (E) hiPSCs were differentiated up to day 25 to immature cortical neurons (iCNs), treated with the indicated concentrations of SRPKIN-1, SGC-CK2-1 or SGC-CK2-1N and FXR2 pS601/3, FXR2, AKT pS129, and AKT analysed by immunoblotting (IB). β-ACTIN is included as a loading control. Data are representative of 4 independent experiments. (F) Model of SRPK-dependent hierarchical post-translational regulation of FXR2, and how this modulates mRNA interaction and function.

Finally, we explored whether SRPK-dependent suppression of CK2-mediated FXR2 phosphorylation also occurs in hiPSC-derived neurons. As observed previously, SRPK inhibition leads to reduced FXR2 S601/S603 phosphorylation and increased FXR2 mobility on Phos-tag immunoblotting, indicating reduced phosphorylation (Fig. 7E). As predicted, CK2 inhibition alone has little or no effect on FXR2 mobility in neurons (Fig. 7E). However, in the presence of SRPK inhibitor, CK2 inhibition suppresses FXR2 phosphorylation (Fig. 7E), confirming that the SRPK/CK2 phosphorylation hierarchy identified in mESCs is also observed in hiPSC-derived neurons. Taken together, our data propose a model whereby SRPK phosphorylation of FXR2 suppresses CK2-mediated phosphorylation and FXR2 Arg methylation, thereby promoting mRNA interaction. This in turn directly impacts on the function of FXR2 in neurons, which is critical for neuronal development and functioning (Fig. 7F).

## DISCUSSION

Intellectual disabilities (IDs) are frequently characterised by variants in genes encoding signalling components such as protein kinases, suggesting that dysregulation of signalling pathways is responsible. However, the precise mechanisms by which dysregulated protein kinase signalling cause IDs are poorly understood. In this study, we uncover a role for Ser-Arg Protein Kinase (SRPK), which is implicated in neurological disorders including IDs and Alzheimer’s disease, in phosphorylation and regulation of Fragile-X Related (FXR)2, an RNA binding protein and known regulator of neuronal processes (Fernández et al., 2015; Guo et al., 2015, 2011). SRPK directly phosphorylates the FXR2 C-terminal intrinsically disordered region, which we show modulates recruitment of further signalling complexes to control layers of phosphorylation and methylation. Specifically, SRPK phosphorylation of FXR2 suppresses recruitment of Casein Kinase (CK)2 and FXR2 methylation, and this controls mRNA binding. Our results demonstrate a key role for SRPK in determining FXR2 function, which is important during neurodevelopment. This provides insight into mechanisms by which signalling is potentially dysregulated in neurological conditions, and possible therapeutic avenues to be exploited, particularly for treatment of Fragile-X Syndrome.

A key mechanistic question concerns how SRPK phosphorylation of FXR2 modulates CK2 recruitment and RNA interaction. The CK2 holoenzyme is a heterotetramer consisting of two catalytic α-subunits and two targeting β-subunits (Litchfield, 2003; Niefind et al., 2001; Núnez de Villavicencio-Diaz et al., 2015). Basic residues in the catalytic cleft of the CK2 α-subunit are responsible for recognition of the characteristic acidic CK2 substrate phosphorylation motif (Kinoshita et al., 2013; Poletto et al., 2008), whilst the juxta-dimer interface of regulatory β-subunits features a substrate docking site, with KSSR pocket binding polyserines and acidic loop (DLEPDEELED) binding polybasic (K, Lys or R, Arg) regions via polar/electrostatic interactions (Cao et al., 2014; Núnez de Villavicencio-Diaz et al., 2015; Poletto et al., 2008). The FXR2 C-terminal IDR has two polyserine (S416-420 and S505-510) and two polyarginine (R546-553 and R585-595) regions; therefore, it is tempting to speculate that SRPK phosphorylation of a CK2 β-subunit docking site prevents recruitment of CK2 to FXR2, which in turn prevents phosphorylation of negative regulatory residues. Indeed, these acidic motifs reside in the FXR2 C-terminal region, in proximity to RNA binding RGG/2RG box motifs. Deposition of negative charge proximal to these motifs may thereby inhibit RNA engagement via electrostatic repulsion of negatively charged RNA.

Similarly, modulation of FXR2 methylation by SRPK likely impacts on RNA interaction. Seven Arg residues in mouse FXR2 are reported to be mono-methylated, two of which are further asymmetrically di-methylated (Guo et al., 2014) (www.phosphosite.org). These include RGG/2RG box motifs, which by analogy to FMRP are likely to modulate FXR2 interaction with RNA (Darnell et al., 2009, 2001; Edwards and Joseph, 2021; Schaeffer et al., 2001). Although the upstream regulatory mechanisms are not known, our data suggest that the type I Arg methyltransferase PRMT1, which is capable of catalysing both mono- and asymmetric di-methylation and is responsible for Arg methylation of FMRP and up to ∼90% of the Arg methylation in human cells (Blackwell et al., 2010b; Stetler et al., 2006b; Tang et al., 2000), specifically interacts with FXR2. However, the interaction of PRMT1 with FXR2 is not modulated by SRPK activity, suggesting that SRPK and/or CK2 modulates methylation via a more indirect mechanism. Alternatively, the existence of possible protein Arg demethylases is currently debated (e.g. JMJD6 (Walport et al., 2016), and although these are not detected in our mass spectrometry analysis of FXR2 complexes, SRPK phosphorylation nevertheless could in principle drive recruitment of an Arg demethylase to modulate FXR2 methylation.

More broadly, the hierarchical governance of FXR2 post-translational modification and function by SRPK represents a key distinction between FXR2 and other FXRPs, most notably FMRP. CK2 has been shown to constitutively phosphorylate FMRP at a conserved S500 (S499 in mouse, S402 in *Drosophila*) site (Bartley et al., 2016; Siomi et al., 2002; J. A. Smith et al., 2020), which is implicated in FMRP oligomerisation and RNA binding (Siomi et al., 2002), ribosomal association (Ceman et al., 2003), and miRNA mediated- and activity dependent-translation (Cheever and Ceman, 2009; Kharod et al., 2023; Muddashetty et al., 2011; Tsang et al., 2019; Zou et al., 2023). This contrasts with FXR2, which is not normally phosphorylated by CK2, because SRPK phosphorylation of FXR2 restricts CK2 recruitment in a manner that is not conserved between FXR2 and other FXRP family members. Therefore, FXR2 post-translational modification and RNA binding function is regulated via a unique SRPK-dependent mechanism, distinct from FMRP.

Finally, this unique FXR2 regulatory mechanism might be exploited for therapeutic benefit in Fragile X-Syndrome, which is caused by progressive loss of FMRP expression via CGG repeat expansion. A potential therapeutic strategy is to compensate for FMRP loss by increasing the RNA binding function of other FXRPs, e.g. FXR2. By employing inhibitors of SRPK and CK2 kinases that directionally modulate FXR2 phosphorylation, it may be possible to increase FXR2 RNA binding function to compensate for FMRP loss in Fragile-X Syndrome. Indeed, our data suggests that FXR2 engages the majority of mRNAs that also interact with FMRP, suggesting functional conservation. Future studies will seek to develop tools to modulate FXR2 phosphorylation in a targeted and specific manner, such that this becomes a viable therapeutic avenue for Fragile-X Syndrome in future. Indeed, post-translational modulation of RNA binding function may represent a general strategy across a broad range of related neurodevelopmental disorders, many of which caused by variants that lead to dysfunction and/or dysregulation of RNA binding proteins (Bhalla et al., 2004; Gustavson et al., 1993; Johansson et al., 2023; Martin et al., 2007; Masson et al., 2025; Shashi et al., 2015, 2000; Tarpey et al., 2007).

## ACKNOWLEDGEMENTS

The authors would like to thank Dr. Houjiang Zhou (MRC-PPU, Faculty of Life Sciences, University of Dundee) for performing the original phosphoproteomic workflow and accompanying data analysis, Dr. Lindsay Davidson and Margarita Kalamara for expertise in hiPSC culture and manipulation, and Dr. Carmen Espejo-Serrano (MRC-PPU, Faculty of Life Sciences, University of Dundee) for help with recombinant FXR2 production. This work was supported by a UKRI BBSRC EASTBIO PhD studentship (PC), a Wellcome Trust Discovery Award 225930/Z/22/Z (ML, EKJH, GMF), and a Wellcome Trust/Royal Society Sir Henry Dale Fellowship 211209/Z/18/Z (GMF).

## AUTHOR CONTRIBUTIONS

PC conceived the study, developed reagents, performed experiments, data analysis, data visualisation, and wrote the paper. ML performed experiments, data analysis, and data visualisation. MS performed initial investigations. EKJH helped with CRISPR gene editing. FBrown developed reagents. RG, and IS ran mass spectrometry samples and performed data analysis. RT and JT performed cDNA cloning and manipulation. MG performed data analysis on phosphoproteomic and eCLIP datasets. FB conceived the study and performed initial investigations. GMF conceived the study, provided data analysis, data visualisation, supervision, funding, and wrote the paper.

## DATA AVAILABILITY

Raw phosphoproteomic profiling mass spectrometry data is available at EBI-PRIDE with identifier PXD068224. Raw affinity purification mass spectrometry data, and *in vitro* and *in vivo* FXR2 phosphopeptide mapping data is available at EBI-PRIDE with identifier PXD088134.

## REFERENCES

Adinolfi, S., Bagni, C., Musco, G., Gibson, T., Mazzarella, L., Pastore, A., 1999. RNA 5, 1248–1258.

Akins, M.R., Berk-Rauch, H.E., Kwan, K.Y., Mitchell, M.E., Shepard, K.A., Korsak, L.I.T., Stackpole, E.E., Warner-Schmidt, J.L., Sestan, N., Cameron, H.A., Fallon, J.R., 2017. Hum. Mol. Genet.

Akins, M.R., Leblanc, H.F., Stackpole, E.E., Chyung, E., Fallon, J.R., 2012. Journal of Comparative Neurology.

Allen, J.J., Lazerwith, S.E., Shokat, K.M., 2005. J. Am. Chem. Soc.

Allen, J.J., Li, M., Brinkworth, C.S., Paulson, J.L., Wang, D., Hübner, A., Chou, W.H., Davis, R.J., Burlingame, A.L., Messing, R.O., Katayama, C.D., Hedrick, S.M., Shokat, K.M., 2007. Nat. Methods.

Anazi, S., Shamseldin, H.E., AlNaqeb, D., Abouelhoda, M., Monies, D., Salih, M.A., Al-Rubeaan, K., Alkuraya, F.S., 2016. Hum. Genet. 135, 773–778.

Anderson, B.R., Chopra, P., Suhl, J.A., Warren, S.T., Bassell, G.J., 2016. Nucleic Acids Res. 44, 6649.

Arancibia, D., Lira, M., Cruz, Y., Barrera, D.P., Montenegro-Venegas, C., Godoy, J.A., Garner, C.C., Inestrosa, N.C., Gundelfinger, E.D., Zamorano, P., Torres, V.I., 2019. Cells 8, 1333.

Asano-Inami, E., Yokoi, A., Sugiyama, M., Hyodo, T., Hamaguchi, T., Kajiyama, H., 2023. Communications Biology 2023 6:1 6, 1–13.

Ascano, M., Mukherjee, N., Bandaru, P., Miller, J.B., Nusbaum, J.D., Corcoran, D.L., Langlois, C., Munschauer, M., Dewell, S., Hafner, M., Williams, Z., Ohler, U., Tuschl, T., 2012. Nature 492, 382.

Aubol, B.E., Adams, J.A., 2022. FEBS J. 289, 7428–7445.

Baltussen, L.L., Rosianu, F., Ultanir, S.K., 2018. Kinases in synaptic development and neurological diseases. Prog. Neuropsychopharmacol. Biol. Psychiatry.

Ban, N., Beckmann, R., Cate, J.H.D., Dinman, J.D., Dragon, F., Ellis, S.R., Lafontaine, D.L.J., Lindahl, L., Liljas, A., Lipton, J.M., McAlear, M.A., Moore, P.B., Noller, H.F., Ortega, J., Panse, V.G., Ramakrishnan, V., Spahn, C.M.T., Steitz, T.A., Tchorzewski, M., Tollervey, D., Warren, A.J., Williamson, J.R., Wilson, D., Yonath, A., Yusupov, M., 2014. Curr. Opin. Struct. Biol. 24, 165–169.

Bartley, C.M., O’Keefe, R.A., Blice-Baum, A., Mihailescu, M.R., Gong, X., Miyares, L., Karaca, E., Bordey, A., 2016. eNeuro 3, ENEURO.0092–16.2016.

Bhalla, K., Phillips, H.A., Crawford, J., McKenzie, O.L.D., Mulley, J.C., Eyre, H., Gardner, A.E., Kremmidiotis, G., Callen, D.F., 2004. Journal of Human Genetics 2004 49:6 49, 308–311.

Blackwell, E., Zhang, X., Ceman, S., 2010a. Hum. Mol. Genet.

Blackwell, E., Zhang, X., Ceman, S., 2010b. Hum. Mol. Genet. 19, 1314.

Bonora, E., Lamb, J.A., Barnby, G., Sykes, N., Moberly, T., Beyer, K.S., Klauck, S.M., Poustka, F., Bacchelli, E., Blasi, F., Maestrini, E., Battaglia, A., Haracopos, D., Pedersen, L., Isager, T., Eriksen, G., Viskum, B., Sorensen, E.-U., Brondum-Nielsen, K., Cotterill, R., Von Engeland, H., De Jonge, M., Kemner, C., Steggehuis, K., Scherpenisse, M., Rutter, M., Bolton, P.F., Parr, J.R., Poustka, A., Bailey, A.J., Monaco, A.P., 2005. European Journal of Human Genetics 13, 198–207.

Borgo, C., Franchin, C., Cesaro, L., Zaramella, S., Arrigoni, G., Salvi, M., Pinna, L.A., 2019. FEBS Journal 286, 1561–1575.

Bracken, C.P., Wall, S.J., Barré, B., Panov, K.I., Ajuh, P.M., Perkins, N.D., 2008. Cancer Res. 68, 7621.

Brown, V., Jin, P., Ceman, S., Darnell, J.C., O’Donnell, W.T., Tenenbaum, S.A., Jin, X., Feng, Y., Wilkinson, K.D., Keene, J.D., Darnell, R.B., Warren, S.T., 2001. Cell 107, 477–487.

Bustos, F., Espejo-Serrano, C., Segarra-Fas, A., Toth, R., Eaton, A.J., Kernohan, K.D., Wilson, M.J., Riley, L.G., Findlay, G.M., 2021. Sci. Rep.

Bustos, F., Segarra-Fas, A., Chaugule, V.K., Brandenburg, L., Branigan, E., Toth, R., Macartney, T., Knebel, A., Hay, R.T., Walden, H., Findlay, G.M., 2018. Cell Rep.

Bustos, F., Segarra-Fas, A., Nardocci, G., Cassidy, A., Antico, O., Davidson, L., Brandenburg, L., Macartney, T.J., Toth, R., Hastie, C.J., Moran, J., Gourlay, R., Varghese, J., Soares, R.F., Montecino, M., Findlay, G.M., 2020. Dev. Cell.

Cao, J.Y., Shire, K., Landry, C., Gish, G.D., Pawson, T., Frappier, L., 2014. Mol. Cell. Biol. 34, 246.

Ceman, S., O’Donnell, W.T., Reed, M., Patton, S., Pohl, J., Warren, S.T., 2003. Hum. Mol. Genet. 12, 3295–3305.

Cesaro, L., Zuliani, A.M., Travain, V.B., Salvi, M., 2023. Kinases and Phosphatases 2023, Vol. 1, Pages 251–264 1, 251–264.

Chang, B., Chen, Y., Zhao, Y., Bruick, R.K., 2007. Science (1979). 318, 444–447.

Cheever, A., Ceman, S., 2009. RNA Biol. 6, 175–178.

Chen, C.H., Chen, H.I., Chien, W.H., Li, L.H., Wu, Y.Y., Chiu, Y.N., Tsai, W.C., Gau, S.S.F., 2017. Sci. Rep. 7, 11919.

Chen, X., Fansler, M.M., Janjoš, U., Ule, J., Mayr, C., 2024. bioRxiv 2023.11.05.565677.

Chiang, T.W.W., Le Sage, C., Larrieu, D., Demir, M., Jackson, S.P., 2016. Scientific Reports 2016 6:1 6, 1–17.

Chiurazzi, P., Schwartz, C.E., Gecz, J., Neri, G., 2008. European Journal of Human Genetics 16, 422–434.

Chowdhury, T.A., Luy, D.A., Scapellato, G., Farache, D., Lee, A.S.Y., Quinn, C.C., 2024. PLoS Biol. 22, e3002876.

Darnell, J.C., Van Driesche, S.J., Zhang, C., Hung, K.Y.S., Mele, A., Fraser, C.E., Stone, E.F., Chen, C., Fak, J.J., Chi, S.W., Licatalosi, D.D., Richter, J.D., Darnell, R.B., 2011. Cell.

Darnell, J.C., Fraser, C.E., Mostovetsky, O., Darnell, R.B., 2009. Hum. Mol. Genet.

Darnell, J.C., Jensen, K.B., Jin, P., Brown, V., Warren, S.T., Darnell, R.B., 2001. Cell 107, 489–499.

Demichev, V., Messner, C.B., Vernardis, S.I., Lilley, K.S., Ralser, M., 2020. Nat. Methods 17, 41–44.

Dictenberg, J.B., Swanger, S.A., Antar, L.N., Singer, R.H., Bassell, G.J., 2008. Dev. Cell 14, 926.

Dolzhanskaya, N., Merz, G., Aletta, J.M., Denman, R.B., 2006. J. Cell Sci. 119, 1933–1946.

Doudna, J.A., Charpentier, E., 2014. The new frontier of genome engineering with CRISPR-Cas9. Science (1979).

Driller, J.H., Tzkendorf, J.L., Depner, H., Siebert, M., Kuropka, B., Weise, C., Piao, C., Petzoldt, A.G., Lehmann, M., Stelzl, U., Zahedi, R., Sickmann, A., Freund, C., Sigrist, S.J., Wahl, M.C., 2019. J. Cell Sci. 132.

Duchon, A., Herault, Y., 2016. DYRK1A, a dosage-sensitive gene involved in neurodevelopmental disorders, Is a target for drug development in down syndrome. Front. Behav. Neurosci.

Edwards, M., Joseph, S., 2021. J. Mol. Biol. 434, 167396.

Edwards, M., Xu, M., Joseph, S., 2020. Sci. Rep.

Fernández, E., Li, K.W., Rajan, N., Rubeis, S. De, Fiers, M., Smit, A.B., Achsel, T., Bagni, C., 2015. Journal of Neuroscience.

Fernandez-Alonso, R., Bustos, F., Budzyk, M., Kumar, P., Helbig, A.O., Hukelmann, J., Lamond, A.I., Lanner, F., Zhou, H., Petsalaki, E., Findlay, G.M., 2020. Nat. Commun. 11, 1–13.

Frints, S.G.M., Ozanturk, A., Rodríguez Criado, G., Grasshoff, U., de Hoon, B., Field, M., Manouvrier-Hanu, S., E. Hickey, S., Kammoun, M., Gripp, K.W., Bauer, C., Schroeder, C., Toutain, A., Mihalic Mosher, T., Kelly, B.J., White, P., Dufke, A., Rentmeester, E., Moon, S., Koboldt, D.C., van Roozendaal, K.E.P., Hu, H., Haas, S.A., Ropers, H.H., Murray, L., Haan, E., Shaw, M., Carroll, R., Friend, K., Liebelt, J., Hobson, L., De Rademaeker, M., Geraedts, J., Fryns, J.P., Vermeesch, J., Raynaud, M., Riess, O., Gribnau, J., Katsanis, N., Devriendt, K., Bauer, P., Gecz, J., Golzio, C., Gontan, C., Kalscheuer, V.M., 2018. Molecular Psychiatry 2018 24:11 24, 1748–1768.

Gao, W.W., Xiao, R.Q., Peng, B.L., Xu, H.T., Shen, H.F., Huang, M.F., Shi, T.T., Yi, J., Zhang, W.J., Wu, X.N., Gao, X., Lin, X.Z., Dorrestein, P.C., Rosenfeld, M.G., Liu, W., 2015a. Proc. Natl. Acad. Sci. U. S. A. 112, E3327–E3336.

Gao, W.W., Xiao, R.Q., Peng, B.L., Xu, H.T., Shen, H.F., Huang, M.F., Shi, T.T., Yi, J., Zhang, W.J., Wu, X.N., Gao, X., Lin, X.Z., Dorrestein, P.C., Rosenfeld, M.G., Liu, W., 2015b. Proc. Natl. Acad. Sci. U. S. A. 112, E3327–E3336.

Gareau, C., Houssin, E., Martel, D., Coudert, L., Mellaoui, S., Huot, M.E., Laprise, P., Mazroui, R., 2013. PLoS One 8, e55342.

Des Georges, A., Dhote, V., Kuhn, L., Hellen, C.U.T., Pestova, T. V., Frank, J., Hashem, Y., 2015. Nature 2015 525:7570 525, 491–495.

Ghosh, G., Adams, J.A., 2011. FEBS J. 278, 587–597.

Giannakouros, T., Nikolakaki, E., Mylonis, I., Georgatsou, E., 2011. FEBS Journal.

Gou, L.T., Lim, D.H., Ma, W., Aubol, B.E., Hao, Y., Wang, X., Zhao, J., Liang, Z., Shao, C., Zhang, Xuan, Meng, F., Li, H., Zhang, Xiaorong, Xu, R., Li, D., Rosenfeld, M.G., Mellon, P.L., Adams, J.A., Liu, M.F., Fu, X.D., 2020. Cell 180, 1212.

Gui, J.F., Lane, W.S., Fu, X.D., 1994a. Nature 369, 678–682.

Gui, J.F., Tronchère, H., Chandler, S.D., Fu, X.D., 1994b. Proc. Natl. Acad. Sci. U. S. A. 91, 10824–10828.

Guo, A., Gu, H., Zhou, J., Mulhern, D., Wang, Y., Lee, K.A., Yang, V., Aguiar, M., Kornhauser, J., Jia, X., Ren, J., Beausoleil, S.A., Silva, J.C., Vemulapalli, V., Bedford, M.T., Comb, M.J., 2014. Molecular and Cellular Proteomics 13.

Guo, W., Polich, E.D., Su, J., Gao, Y., Christopher, D.M., Allan, A.M., Wang, M., Wang, F., Wang, G., Zhao, X., 2015. Cell Rep.

Guo, W., Zhang, L., Christopher, D.M., Teng, Z.Q., Fausett, S.R., Liu, C., George, O.L., Klingensmith, J., Jin, P., Zhao, X., 2011. Neuron.

Gustavson, K.H., Anneren, G., Malmgren, H., Dahl, N., Ljunggren, C.G., Backman, H., 1993. Am. J. Med. Genet. 45, 654–658.

Hagkarim, N.C., Grand, R.J., 2020. Cells 9, 2379.

Hatcher, J.M., Wu, G., Zeng, C., Zhu, J., Meng, F., Patel, S., Wang, W., Ficarro, S.B., Leggett, A.L., Powell, C.E., Marto, J.A., Zhang, K., Ki Ngo, J.C., Fu, X.D., Zhang, T., Gray, N.S., 2018a. Cell Chem. Biol.

Hatcher, J.M., Wu, G., Zeng, C., Zhu, J., Meng, F., Patel, S., Wang, W., Ficarro, S.B., Leggett, A.L., Powell, C.E., Marto, J.A., Zhang, K., Ki Ngo, J.C., Fu, X.D., Zhang, T., Gray, N.S., 2018b. Cell Chem. Biol. 25, 460–470.e6.

Hong, Y., Chan, C.B., Kwon, I.S., Li, X., Song, M., Lee, H.P., Liu, X., Sompol, P., Jin, P., Lee, H.G., Yu, S.P., Ye, K., 2012. Journal of Neuroscience.

Hou, K., Zheng, X., 2024. Genes (Basel). 15, 1118.

Hu, H., Haas, S.A., Chelly, J., Van Esch, H., Raynaud, M., De Brouwer, A.P.M., Weinert, S., Froyen, G., Frints, S.G.M., Laumonnier, F., Zemojtel, T., Love, M.I., Richard, H., Emde, A.K., Bienek, M., Jensen, C., Hambrock, M., Fischer, U., Langnick, C., Feldkamp, M., Wissink-Lindhout, W., Lebrun, N., Castelnau, L., Rucci, J., Montjean, R., Dorseuil, O., Billuart, P., Stuhlmann, T., Shaw, M., Corbett, M.A., Gardner, A., Willis-Owen, S., Tan, C., Friend, K.L., Belet, S., Van Roozendaal, K.E.P., Jimenez-Pocquet, M., Moizard, M.P., Ronce, N., Sun, R., O’Keeffe, S., Chenna, R., Van Bömmel, A., Göke, J., Hackett, A., Field, M., Christie, L., Boyle, J., Haan, E., Nelson, J., Turner, G., Baynam, G., Gillessen-Kaesbach, G., Müller, U., Steinberger, D., Budny, B., Badura-Stronka, M., Latos-Bieleńska, A., Ousager, L.B., Wieacker, P., Rodríguez Criado, G., Bondeson, M.L., Annerén, G., Dufke, A., Cohen, M., Van Maldergem, L., Vincent-Delorme, C., Echenne, B., Simon-Bouy, B., Kleefstra, T., Willemsen, M., Fryns, J.P., Devriendt, K., Ullmann, R., Vingron, M., Wrogemann, K., Wienker, T.F., Tzschach, A., Van Bokhoven, H., Gecz, J., Jentsch, T.J., Chen, W., Ropers, H.H., Kalscheuer, V.M., 2015. Mol. Psychiatry 21, 133.

Iwakawa, H. oki, Tomari, Y., 2022. Mol. Cell 82, 30–43.

Jang, S.W., Yang, S.J., Ehlén, Å., Dong, S., Khoury, H., Chen, J., Persson, J.L., Ye, K., 2008. Cancer Res.

Jeong, B.C., Bae, S.J., Ni, L., Zhang, X., Bai, X. chen, Luo, X., 2021. Nat. Struct. Mol. Biol. 28, 290–299.

Jeong, S., Nikiforov, T.T., 2018. 10.2144/99276rr01 27, 1232–1238.

Johansson, J., Lidéus, S., Frykholm, C., Gunnarsson, C., Mihalic, F., Gudmundsson, S., Ekvall,B S., Molin, A.M., Pham, M., Vihinen, M., Lagerstedt-Robinson, K., Nordgren, A., Jemth, P., Ameur, A., Annerén, G., Wilbe, M., Bondeson, M.L., 2023. European Journal of Human Genetics 2023 32:3 32, 333–341.

Johnson, E.L., Fetter, R.D., Davis, G.W., 2009. PLoS Biol. 7, e1000193.

Johnson, J.L., Yaron, T.M., Huntsman, E.M., Kerelsky, A., Song, J., Regev, A., Lin, T.Y., Liberatore, K., Cizin, D.M., Cohen, B.M., Vasan, N., Ma, Y., Krismer, K., Robles, J.T., van de Kooij, B., van Vlimmeren, A.E., Andrée-Busch, N., Käufer, N.F., Dorovkov, M. V., Ryazanov, A.G., Takagi, Y., Kastenhuber, E.R., Goncalves, M.D., Hopkins, B.D., Elemento, O., Taatjes, D.J., Maucuer, A., Yamashita, A., Degterev, A., Uduman, M., Lu, J., Landry, S.D., Zhang, B., Cossentino, I., Linding, R., Blenis, J., Hornbeck, P. V., Turk, B.E., Yaffe, M.B., Cantley, L.C., 2023. Nature 2023 613:7945 613, 759–766.

Kagda, M.S., Lam, B., Litton, C., Small, C., Sloan, C.A., Spragins, E., Tanaka, F., Whaling, I., Gabdank, I., Youngworth, I., Strattan, J.S., Hilton, J., Jou, J., Au, J., Lee, J.W., Andreeva, K., Graham, K., Lin, K., Simison, M., Jolanki, O., Sud, P., Assis, P., Adenekan, P., Miyasato, S., Zhong, W., Luo, Y., Myers, Z., Cherry, J.M., Hitz, B.C., 2025. Nat. Commun. 16, 9592.

Kharod, S.C., Hwang, D., Choi, H., Yoon, K.J., Castillo, P.E., Singer, R.H., Yoon, Y.J., 2023. bioRxiv 2023.03.15.532613.

Kinoshita, T., Nakaniwa, T., Sekiguchi, Y., Sogabe, Y., Sakurai, A., Nakamura, S., Nakanishi, I., 2013. J. Synchrotron Radiat. 20, 974.

Kirkpatrick, L.L., McIlwain, K.A., Nelson, D.L., 2001. Genomics.

Koizumi, J., Okamoto, Y., Onogi, H., Mayeda, A., Krainer, A.R., Hagiwara, M., 1999. Journal of Biological Chemistry 274, 11125–11131.

Kroupova, A., Ackle, F., Asanović, I., Weitzer, S., Boneberg, F.M., Faini, M., Leitner, A., Chui, A., Aebersold, R., Martinez, J., Jinek, M., 2021. Elife 10.

Kuroyanagi, N., Onogi, H., Wakabayashi, T., Hagiwara, M., 1998. Biochem. Biophys. Res. Commun. 242, 357–364.

Kyriacou, S. V., Deutscher, M.P., 2008. Mol. Cell 29, 419–427.

Lawrence, P., Conderino, J.S., Rieder, E., 2014. Virology 452–453, 1–11.

Leal, J.A., Estrada-Tobar, Z.M., Wade, F., Mendiola, A.J.P., Meza, A., Mendoza, M., Nerenberg, P.S., Zurita-Lopez, C.I., 2020. Arch. Biochem. Biophys. 698, 108716.

Lenard, A.J., Hutten, S., Zhou, Q., Usluer, S., Zhang, F., Bourgeois, B.M.R., Dormann, D., Madl, T., 2021. Front. Mol. Biosci.

Liao, Y., Andronov, L., Liu, X., Lin, J., Guerber, L., Lu, L., Agote-Arán, A., Pangou, E., Ran, L., Kleiss, C., Qu, M., Schmucker, S., Cirillo, L., Zhang, Z., Riveline, D., Gotta, M., Klaholz, B.P., Sumara, I., 2024. Journal of Cell Biology 223.

Linder, B., Plöttner, O., Kroiss, M., Hartmann, E., Laggerbauer, B., Meister, G., Keidel, E., Fischer, U., 2008. Hum. Mol. Genet. 17, 3236–3246.

Litchfield, D.W., 2003. Biochem. J 369, 1–15.

Liu, W., Ma, Q., Wong, K., Li, W., Ohgi, K., Zhang, J., Aggarwal, A.K., Rosenfeld, M.G., 2013. Cell 155, 1581–1595.

Loomis, R.J., Naoe, Y., Parker, J.B., Savic, V., Bozovsky, M.R., Macfarlan, T., Manley, J.L., Chakravarti, D., 2009. Mol. Cell.

Lowe, T.L., Valencia, D.A., Velasquez, V.E., Quinlan, M.E., Clarke, S.G., 2024. J. Biol. Chem. 300, 107857.

Ludwig, T.E., Levenstein, M.E., Jones, J.M., Berggren, W.T., Mitchen, E.R., Frane, J.L., Crandall, L.J., Daigh, C.A., Conard, K.R., Piekarczyk, M.S., Llanas, R.A., Thomson, J.A., 2006. Nature Biotechnology 2006 24:2 24, 185–187.

Lukasiewicz, R., Nolen, B., Adams, J.A., Ghosh, G., 2007a. J. Mol. Biol. 367, 249–261.

Lukasiewicz, R., Velazquez-Dones, A., Huynh, N., Hagopian, J., Fu, X.D., Adams, J., Ghosh, G., 2007b. Journal of Biological Chemistry 282, 23036–23043.

Di Maira, G., Salvi, M., Arrigoni, G., Marin, O., Sarno, S., Brustolon, F., Pinna, L.A., Ruzzene, M., 2005. Cell Death & Differentiation 2005 12:6 12, 668–677.

Maroof, A.M., Keros, S., Tyson, J.A., Ying, S.W., Ganat, Y.M., Merkle, F.T., Liu, B., Goulburn, A., Stanley, E.G., Elefanty, A.G., Widmer, H.R., Eggan, K., Goldstein, P.A., Anderson, S.A., Studer, L., 2013. Cell Stem Cell 12, 559–572.

Martin, C.L., Duvall, J.A., Ilkin, Y., Simon, J.S., Arreaza, M.G., Wilkes, K., Alvarez-Retuerto, A., Whichello, A., Powell, C.M., Rao, K., Cook, E., Geschwind, D.H., 2007. American Journal of Medical Genetics Part B: Neuropsychiatric Genetics 144B, 869–876.

Masson, A., Paccaud, J., Orefice, M., Colin, E., Mäkitie, O., Cormier-Daire, V., Relator, R., Ghosh, S., Strub, J.M., Schaeffer-Reiss, C., Marcelis, C., Koolen, D.A., Pfundt, R., de Boer, E., Vissers, L.E.L.M., Gardeitchik, T., Aarts, L.A.M., Rinne, T., Terhal, P.A., Verbeek, N.E., Zuurbier, L.C., Plomp, A.S., Wessels, M.W., de Man, S.A., Bouman, A., Bird, L.M., Saadeh-Haddad, R., Guillen Sacoto, M.J., Person, R., Gooch, C., Hurst, A.C.E., Thompson, M.L., Hiatt, S.M., Littlejohn, R.O., Roeder, E.R., Mori, M., Hickey, S.E., Hunter, J.M., Lee, K., Osman, K., Halloun, R., Bachmann-Gagescu, R., Rauch, A., Wieczorek, D., Platzer, K., Luppe, J., Duplomb-Jego, L., It, F. El, Duffourd, Y., Mau-Them, F.T., Huber, C., Gordon, C.T., Taylan, F., Mäkitie, R.E., Costantini, A., Valta, H., Robertson, S., Poke, G., Francoise, M., Ciolfi, A., Tartaglia, M., Ekhilevitch, N., Zaid, R., Levy, M.A., Kerkhof, J., McConkey, H., Delanne, J., Chevarin, M., Vautrot, V., Bourgeois, V., Nguyen, S., Marle, N., Callier, P., Safraou, H., Morgan, A., Amor, D.J., Hildebrand, M.S., Coman, D., Mucca, M.A., Thevenon, J., Laffargue, F., Bilan, F., Pebrel-Richard, C., Yoon, G., Axford, M.M., Pérez-Jurado, L.A., Sevilla-Porras, M., Black, D.L., Philippe, C., Sadikovic, B., Thauvin-Robinet, C., Olivier-Faivre, L., Ori, M., Thomas, Q., Vitobello, A., 2025. J. Clin. Invest. 135, e182100.

Maulik, P.K., Mascarenhas, M.N., Mathers, C.D., Dua, T., Saxena, S., 2011. Res. Dev. Disabil. 32, 419–436.

Maurin, T., Melko, M., Abekhoukh, S., Khalfallah, O., Davidovic, L., Jarjat, M., D’Antoni, S., Catania, M.V., Moine, H., Bechara, E., Bardoni, B., 2015. Nucleic Acids Res. 43, 8540–8550.

McRae, J.F., Clayton, S., Fitzgerald, T.W., Kaplanis, J., Prigmore, E., Rajan, D., Sifrim, A., Aitken, S., Akawi, N., Alvi, M., Ambridge, K., Barrett, D.M., Bayzetinova, T., Jones, P., Jones, W.D., Menendez, L., Yatskievych, T.A., Antin, King, D., Krishnappa, N., Mason, L.E., Singh, T., Tivey, A.R., Ahmed, M., Anjum, U., Archer, H., Armstrong, R., Awada, J., Balasubramanian, M., Banka, S., Baralle, D., Barnicoat, A., Batstone, P., Baty, D., Bennett, C., Berg, J., Bernhard, B., Bevan, A.P., Bitner-Glindzicz, M., Blair, E., Blyth, M., Bohanna, D., Bourdon, L., Bourn, D., Bradley, L., Brady, A., Brent, S., Brewer, C., Brunstrom, K., Bunyan, D.J., Burn, J., Canham, N., Castle, B., Chandler, K., Chatzimichali, E., Cilliers, D., Clarke, A., Clasper, S., Clayton-Smith, J., Clowes, V., Coates, A., Cole, T., Colgiu, I., Collins, A., Collinson, M.N., Connell, F., Cooper, N., Cox, H., Cresswell, L., Cross, G., Crow, Y., D’Alessandro, M., Dabir, T., Davidson, R., Davies, S., De Vries, D., Dean, J., Deshpande, C., Devlin, G., Dixit, A., Dobbie, A., Donaldson, A., Donnai, D., Donnelly, D., Donnelly, C., Douglas, A., Douzgou, S., Duncan, A., Eason, J., Ellard, S., Ellis, I., Elmslie, F., Evans, K., Everest, S., Fendick, T., Fisher, R., Flinter, F., Foulds, N., Fry, A., Fryer, A., Gardiner, C., Gaunt, L., Ghali, N., Gibbons, R., Gill, H., Goodship, J., Goudie, D., Gray, E., Green, A., Greene, P., Greenhalgh, L., Gribble, S., Harrison, R., Harrison, L., Harrison, V., Hawkins, R., He, L., Hellens, S., Henderson, A., Hewitt, S., Hildyard, L., Hobson, E., Holden, S., Holder, M., Holder, S., Hollingsworth, G., Homfray, T., Humphreys, M., Hurst, J., Hutton, B., Ingram, S., Irving, M., Islam, L., Jackson, A., Jarvis, J., Jenkins, L., Johnson, D., Jones, E., Josifova, D., Joss, S., Kaemba, B., Kazembe, S., Kelsell, R., Kerr, B., Kingston, H., Kini, U., Kinning, E., Kirby, G., Kirk, C., Kivuva, E., Kraus, A., Kumar, D., Ajith Kumar, V.K., Lachlan, K., Lam, W., Lampe, A., Langman, C., Lees, M., Lim, D., Longman, C., Lowther, G., Lynch, S.A., Magee, A., Maher, E., Male, A., Mansour, S., Marks, K., Martin, K., Maye, U., McCann, E., McConnell, V., McEntagart, M., McGowan, R., McKay, K., McKee, S., McMullan, D.J., McNerlan, S., McWilliam, C., Mehta, S., Metcalfe, K., Middleton, A., Miedzybrodzka, Z., Miles, E., Mohammed, S., Montgomery, T., Moore, D., Morgan, S., Morton, J., Mugalaasi, H., Murday, V., Murphy, H., Naik, S., Nemeth, A., Nevitt, L., Newbury-Ecob, R., Norman, A., O’Shea, R., Ogilvie, C., Ong, K.R., Park, S.M., Parker, M.J., Patel, C., Paterson, J., Payne, S., Perrett, D., Phipps, J., Pilz, D.T., Pollard, M., Pottinger, C., Poulton, J., Pratt, N., Prescott, K., Price, S., Pridham, A., Procter, A., Purnell, H., Quarrell, O., Ragge, N., Rahbari, R., Randall, J., Rankin, J., Raymond, L., Rice, D., Robert, L., Roberts, E., Roberts, J., Roberts, P., Roberts, G., Ross, A., Rosser, E., Saggar, A., Samant, S., Sampson, J., Sandford, R., Sarkar, A., Schweiger, S., Scott, R., Scurr, I., Selby, A., Seller, A., Sequeira, C., Shannon, N., Sharif, S., Shaw-Smith, C., Shearing, E., Shears, D., Sheridan, E., Simonic, I., Singzon, R., Skitt, Z., Smith, A., Smith, K., Smithson, S., Sneddon, L., Splitt, M., Squires, M., Stewart, F., Stewart, H., Straub, V., Suri, M., Sutton, V., Swaminathan, G.J., Sweeney, E., Tatton-Brown, K., Taylor, C., Taylor, R., Tein, M., Temple, I.K., Thomson, J., Tischkowitz, M., Tomkins, S., Torokwa, A., Treacy, B., Turner, C., Turnpenny, P., Tysoe, C., Vandersteen, A., Varghese, V., Vasudevan, P., Vijayarangakannan, P., Vogt, J., Wakeling, E., Wallwark, S., Waters, J., Weber, A., Wellesley, D., Whiteford, M., Widaa, S., Wilcox, S., Wilkinson, E., Williams, D., Williams, N., Wilson, L., Woods, G., Wragg, C., Wright, M., Yates, L., Yau, M., Nellåker, C., Firth, H. V., Wright, C.F., FitzPatrick, D.R., Barrett, J.C., Hurles, M.E., 2017. Nature 542, 433–438.

Menendez, L., Yatskievych, T.A., Antin, P.B., Dalton, S., 2011. Proc. Natl. Acad. Sci. U. S. A. 108, 19240–19245.

Menon, R.P., Gibson, T.J., Pastore, A., 2004. J. Mol. Biol. 343, 43–53.

Mosca, T.J., Luginbuhl, D.J., Wang, I.E., Luo, L., 2017. Elife 6, e27347.

Muddashetty, R.S., Nalavadi, V.C., Gross, C., Yao, X., Xing, L., Laur, O., Warren, S.T., Bassell, G.J., 2011. Mol. Cell 42, 673.

Müller, J.A., Betzin, J., Santos-Tejedor, J., Mayer, A., Oprişoreanu, A.M., Engholm-Keller, K., Paulußen, I., Gulakova, P., McGovern, T.D., Gschossman, L.J., Schönhense, E., Wark, J.R., Lamprecht, A., Becker, A.J., Waardenberg, A.J., Graham, M.E., Dietrich, D., Schoch, S., 2022. Cell Rep. 39.

Muñoz, I.M., Morgan, M.E., Peltier, J., Weiland, F., Gregorczyk, M., Brown, F.C., Macartney, T., Toth, R., Trost, M., Rouse, J., 2018. EMBO J. 37, e99559.

Nakagawa, O., Arnold, M., Nakagawa, M., Hamada, H., Shelton, J.M., Kusano, H., Harris, T.M., Childs, G., Campbell, K.P., Richardson, J.A., Nishino, I., Olson, E.N., 2005. Genes Dev. 19, 2066.

Neri, G., Schwartz, C.E., Lubs, H.A., Stevenson, R.E., 2018. Am. J. Med. Genet. A 176, 1375.

Niefind, K., Guerra, B., Ermakowa, I., Issinger, O.G., 2001. EMBO Journal 20, 5320–5331.

Nieratschker, V., Schubert, A., Jauch, M., Bock, N., Bucher, D., Dippacher, S., Krohne, G., Asan, E., Buchner, S., Buchner, E., 2009. PLoS Genet. 5, e1000700.

Niranjan, T.S., Skinner, C., May, M., Turner, T., Rose, R., Stevenson, R., Schwartz, C.E., Wang, T., 2015. PLoS One 10, e0116454.

Nolen, B., Taylor, S., Ghosh, G., 2004. Mol. Cell 15, 661–675.

Van Nostrand, E.L., Freese, P., Pratt, G.A., Wang, X., Wei, X., Xiao, R., Blue, S.M., Chen, J.Y., Cody, N.A.L., Dominguez, D., Olson, S., Sundararaman, B., Zhan, L., Bazile, C., Bouvrette, L.P.B., Bergalet, J., Duff, M.O., Garcia, K.E., Gelboin-Burkhart, C., Hochman, M., Lambert, N.J., Li, H., McGurk, M.P., Nguyen, T.B., Palden, T., Rabano, I., Sathe, S., Stanton, R., Su, A., Wang, R., Yee, B.A., Zhou, B., Louie, A.L., Aigner, S., Fu, X.D., Lécuyer, E., Burge, C.B., Graveley, B.R., Yeo, G.W., 2020. Nature 2020 583:7818 583, 711–719.

Van Nostrand, E.L., Pratt, G.A., Shishkin, A.A., Gelboin-Burkhart, C., Fang, M.Y., Sundararaman, B., Blue, S.M., Nguyen, T.B., Surka, C., Elkins, K., Stanton, R., Rigo, F., Guttman, M., Yeo, G.W., 2016. Nat. Methods 13, 508.

Nourbakhsh, K., Yadav, S., 2021. Front. Cell. Neurosci. 15, 624648.

Núnez de Villavicencio-Diaz, T., Mazola, Y., Perera Negrín, Y., Cruz García, Y., Guirola Cruz, O., Perea Rodríguez, S.E., 2015. Biochem. Biophys. Rep. 4, 20–27.

Ong, S.E., Mittler, G., Mann, M., 2004. Nat. Methods 1, 119–126.

Papoutsopoulou, S., Nikolakaki, E., Giannakouros, T., 1999. Biochem. Biophys. Res. Commun. 255, 602–607.

Patel, D.R., Cabral, M.D., Ho, A., Merrick, J., 2020. Transl. Pediatr. 9, S23.

Poletto, G., Vilardell, J., Marin, O., Pagano, M.A., Cozza, G., Sarno, S., Falqués, A., Itarte, E., Pinna, L.A., Meggio, F., 2008. Biochemistry 47, 8317–8325.

Qi, Y., Zhang, X.J., Renier, N., Wu, Z., Atkin, T., Sun, Z., Ozair, M.Z., Tchieu, J., Zimmer, B., Fattahi, F., Ganat, Y., Azevedo, R., Zeltner, N., Brivanlou, A.H., Karayiorgou, M., Gogos, J., Tomishima, M., Tessier-Lavigne, M., Shi, S.H., Studer, L., 2017. Nat. Biotechnol. 35, 154–163.

Quach, T.T., Stratton, H.J., Khanna, R., Kolattukudy, P.E., Honnorat, J., Meyer, K., Duchemin, A.M., 2021. Intellectual disability: dendritic anomalies and emerging genetic perspectives. Acta Neuropathol.

Riggs, C.L., Kedersha, N., Amarsanaa, M., Zubair, S.N., Ivanov, P., Anderson, P., 2024. Journal of Cell Biology 223.

Roychaudhury, A., Lee, Y.R., Choi, T.I., Thomas, M.G., Khan, T.N., Yousaf, H., Skinner, C., Maconachie, G., Crosier, M., Horak, H., Constantinescu, C.S., Kim, T.Y., Lee, K.H., Kyung, J.J., Wang, T., Ku, B., Chodirker, B.N., Hammer, M.F., Gottlob, I., Norton, W.H.J., Gerlai, R., Kim, H.G., Graziano, C., Pippucci, T., Iovino, E., Montanari, F., Severi, G., Toro, C., Boerkoel, C.F., Cha, H.S., Choi, C.Y., Kim, S., Yoon, J.H., Gilmore, K., Vora, N.L., Davis, E.E., Chudley, A.E., Schwartz, C.E., Kim, C.H., 2024. Ann. Neurol. 96, 914–931.

Scarpitti, M.K.R., Warrick, J.E., Yoder, E.L., Kearse, M.G., 2022. Journal of Biological Chemistry 298, 102660.

Schaeffer, C., Bardoni, B., Mandel, J.L., Ehresmann, B., Ehresmann, C., Moine, H., 2001. EMBO J. 20, 4803.

Schenck, A., Bardoni, B., Moro, A., Bagni, C., Mandel, J.L., 2001. Proc. Natl. Acad. Sci. U. S. A. 98, 8844–8849.

Seo, M.H., Yeo, S., 2021. Int. J. Mol. Sci. 22, 9375.

Shashi, V., Berry, M.N., Shoaf, S., Sciote, J.J., Goldstein, D., Hart, T.C., 2000. Am. J. Hum. Genet. 66, 469–479.

Shashi, V., Xie, P., Schoch, K., Goldstein, D.B., Howard, T.D., Berry, M.N., Schwartz, C.E., Cronin, K., Sliwa, S., Allen, A., Need, A.C., 2015. Clin. Genet. 88, 386–390.

Shcherbakova, L., Pardo, M., Roumeliotis, T., Choudhary, J., 2023. Wellcome Open Res. 6, 260.

Shuvalova, E., Shuvalov, A., Al Sheikh, W., Ivanov, A. V., Biziaev, N., Egorova, T. V., Dmitriev, S.E., Terenin, I.M., Alkalaeva, E., 2025. Nucleic Acids Res. 53, 161.

Siebel, C.W., Feng, L., Guthrie, C., Fu, X.D., 1999. Proc. Natl. Acad. Sci. U. S. A. 96, 5440–5445.

Siomi, M.C., Higashijima, K., Ishizuka, A., Siomi, H., 2002. Mol. Cell. Biol. 22, 8438.

Smith, D.L., Erce, M.A., Lai, Y.W., Tomasetig, F., Hart-Smith, G., Hamey, J.J., Wilkins, M.R., 2020. J. Mol. Biol. 432, 448–466.

Smith, J.A., Curry, E.G., Eric Blue, R., Roden, C., Dundon, S.E.R., Rodríguez-Vargas, A., Jordan, D.C., Chen, X., Lyons, S.M., Crutchley, J., Anderson, P., Horb, M.E., Gladfelter, A.S., Giudice, J., 2020. Journal of Cell Biology 219.

Stackpole, E.E., Akins, M.R., Ivshina, M., Murthy, A.C., Fawzi, N.L., Fallon, J.R., 2019. Biol. Open 8.

Stenson, P.D., Mort, M., Ball, E. V., Chapman, M., Evans, K., Azevedo, L., Hayden, M., Heywood, S., Millar, D.S., Phillips, A.D., Cooper, D.N., 2020. Hum. Genet. 139, 1197–1207.

Stetler, A., Winograd, C., Sayegh, J., Cheever, A., Patton, E., Zhang, X., Clarke, S., Ceman, S., 2006a. Hum. Mol. Genet. 15, 87–96.

Stetler, A., Winograd, C., Sayegh, J., Cheever, A., Patton, E., Zhang, X., Clarke, S., Ceman, S., 2006b. Hum. Mol. Genet.

Taha, M.S., Haghighi, F., Stefanski, A., Nakhaei-Rad, S., Kazemein Jasemi, N.S., Al Kabbani, M.A., Görg, B., Fujii, M., Lang, P.A., Häussinger, D., Piekorz, R.P., Stühler, K., Ahmadian, M.R., 2021. FEBS J. 288, 837–860.

Tamanini, F., Van Unen, L., Bakker, C., Sacchi, N., Galjaard, H., Oostra, B.A., Hoogeveen, A.T., 1999. Biochemical Journal 343, 517.

Tang, J., Kao, P.N., Herschman, H.R., 2000. Journal of Biological Chemistry 275, 19866–19876.

Tarpey, P.S., Lucy Raymond, F., Nguyen, L.S., Rodriguez, J., Hackett, A., Vandeleur, L., Smith, R., Shoubridge, C., Edkins, S., Stevens, C., O’Meara, S., Tofts, C., Barthorpe, S., Buck, G., Cole, J., Halliday, K., Hills, K., Jones, D., Mironenko, T., Perry, J., Varian, J., West, S., Widaa, S., Teague, J., Dicks, E., Butler, A., Menzies, A., Richardson, D., Jenkinson, A., Shepherd, R., Raine, K., Moon, J., Luo, Y., Parnau, J., Bhat, S.S., Gardner, A., Corbett, M., Brooks, D., Thomas, P., Parkinson-Lawrence, E., Porteous, M.E., Warner, J.P., Sanderson, T., Pearson, P., Simensen, R.J., Skinner, C., Hoganson, G., Superneau, D., Wooster, R., Bobrow, M., Turner, G., Stevenson, R.E., Schwartz, C.E., Andrew Futreal, P., Srivastava, A.K., Stratton, M.R., Gécz, J., 2007. Nature Genetics 2007 39:9 39, 1127–1133.

Tønne, E., Holdhus, R., Stansberg, C., Stray-Pedersen, A., Petersen, K., Brunner, H.G., Gilissen, C., Hoischen, A., Prescott, T., Steen, V.M., Fiskerstrand, T., 2015. European Journal of Human Genetics 2015 23:12 23, 1652–1656.

Tsang, B., Arsenault, J., Vernon, R.M., Lin, H., Sonenberg, N., Wang, L.Y., Bah, A., Forman-Kay, J.D., 2019. Proc. Natl. Acad. Sci. U. S. A.

Turner, G., Webb, T., Wake, S., Robinson, H., 1996. Am. J. Med. Genet.

Verheij, C., Bakker, C.E., De Graaff, E., Keulemans, J., Willemsen, R., Verkerk, A.J.M.H., Galjaard, H., Reuser, A.J.J., Hoogeveen, A.T., Oostra, B.A., 1993. Nature.

Vijayakumar, A., Majumder, M., Yin, S., Brobbey, C., Karam, J., Howley, B., Howe, P.H., Berto, S., Madan, L.K., Gan, W., Palanisamy, V., 2024. Nucleic Acids Res. 52, 7225–7244.

Walport, L.J., Hopkinson, R.J., Chowdhury, R., Schiller, R., Ge, W., Kawamura, A., Schofield, C.J., 2016. Nature Communications 2016 7:1 7, 11974-.

Wang, H.-Y., Lin, W., Dyck, J.A., Yeakley, J.M., Songyang, Z., Cantley, L.C., Fu, X.-D., 1998. SRPK2: A Differentially Expressed SR Protein-specific Kinase Involved in Mediating the Interaction and Localization of Pre-mRNA Splicing Factors in Mammalian Cells, The Journal of Cell Biology.

Wang, Q., Amato, S.P., Rubitski, D.M., Hayward, M.H., Kormos, B.L., Verhoest, P.R., Xu, L., Brandon, N.J., Ehlers, M.D., 2016. J. Pharmacol. Exp. Ther. 356, 410–423.

Wang, Z.H., Liu, P., Liu, X., Manfredsson, F.P., Sandoval, I.M., Yu, S.P., Wang, J.Z., Ye, K., 2017. Mol. Cell.

Wells, C.I., Drewry, D.H., Pickett, J.E., Tjaden, A., Krämer, A., Müller, S., Gyenis, L., Menyhart, D., Litchfield, D.W., Knapp, S., Axtman, A.D., 2021. Cell Chem. Biol. 28, 546–558.e10.

Widowati, E.W., Ernst, S., Hausmann, R., Müller-Newen, G., Becker, W., 2018. Biol. Open 7, bio032862.

Yang, Z., Liczmanska, M., Hogg, E.K.J., Wallace, I., Zhou, H., Gourlay, R., Squires, I., Li, Z., Hao, Y., Brown, F., Toth, R., Macartney, T., Hastie, C.J., Qi, Y.A., Gierlinski, M., Bustos, F., Findlay, G.M., 2025. bioRxiv 2025.09.19.677315.

Yaron, T.M., Heaton, B.E., Levy, T.M., Johnson, J.L., Jordan, T.X., Cohen, B.M., Kerelsky, A., Lin, T.Y., Liberatore, K.M., Bulaon, D.K., Van Nest, S.J., Koundouros, N., Kastenhuber, E.R., Mercadante, M.N., Shobana-Ganesh, K., He, L., Schwartz, R.E., Chen, S., Weinstein, H., Elemento, O., Piskounova, E., Nilsson-Payant, B.E., Lee, G., Trimarco, J.D., Burke, K.N., Hamele, C.E., Chaparian, R.R., Harding, A.T., Tata, A., Zhu, X., Tata, P.R., Smith, C.M., Possemato, A.P., Tkachev, S.L., Hornbeck, P. V., Beausoleil, S.A., Anand, S.K., Aguet, F., Getz, G., Davidson, A.D., Heesom, K., Kavanagh-Williamson, M., Matthews, D.A., TenOever, B.R., Cantley, L.C., Blenis, J., Heaton, N.S., 2022. Sci. Signal. 15, eabm0808.

Yun, C.Y., Fu, X.D., 2000. Journal of Cell Biology 150, 707–718.

Zhang, Y., O’Connor, J.P., Siomi, M.C., Srinivasan, S., Dutra, A., Nussbaum, R.L., Dreyfuss, G., 1995. EMBO Journal.

Zou, Z., Wei, J., Chen, Y., Kang, Y., Shi, H., Yang, F., Shi, Z., Chen, S., Zhou, Y., Sepich-Poore, C., Zhuang, X., Zhou, X., Jiang, H., Wen, Z., Jin, P., Luo, C., He, C., 2023. Mol. Cell 83, 4304–4317.e8.

