## Supplemental Materials for "SRPK governs hierarchical and directional post-translational modulation of Fragile-X Related protein function"

### SUPPLEMENTARY MATERIALS

#### Table S1: List of antibodies

| Antibody target | Supplier | Cat.no. | Type of Antibody | Application | |
|---|---|---|---|---|---|
| **Primary antibodies:** | | | | | |
| **AKT1 pS129** | Abcam | ab133458 | Rabbit monoclonal | 1:1000 | |
| **Alpha Tubulin** | Proteintech | 66031-1-Ig | Mouse monoclonal | WB (1:10000) | |
| **Asymmetric Di-Methyl Arginine Motif [adme-R]** | Cell Signaling Technology (CST) | 13522 | Rabbit monoclonal | WB (1:1000) | |
| **B-actin** | CST | CST | Rabbit polyclonal | WB (1:2500) | |
| **CSNK2A1** | Proteintech | 10992-1-AP | Rabbit polyclonal | 1:5000 | |
| **CSNK2B** | Proteintech | 20234-1-AP | Rabbit polyclonal | 1:2000 | |
| **E-Cadherin** | BD | 610181 | Mouse monoclonal | WB (1:1000) | |
| **ERK1/2** | MRC PPU Reagents and Service | S221B | Sheep polyclonal | WB (1:2000) | |
| **FOXG1** | Abcam | ab196868 | Rabbit monoclonal | WB (1:1000) | |
| **FXR1** | CST | 12295 | Rabbit Monoclonal | WB (1:2000) | |
| **FXR2** | CST | 7098S | Rabbit monoclonal | WB (1:1000) | |
| **FXR2** | Merck | HPA022997 | Rabbit monoclonal | IF (1:250) | |
| **FXR2 (1-354 aa)** | Proteintech | 12552-1-AP | Rabbit polyclonal | WB (1:1000) | |
| **Fxr2 pS602/S604 (3rd and 4th bleed)** | MRC PPU Reagents and Service (R) | DA257 | Sheep polyclonal | WB (1µl/mL) | |
| **GST** | DSTT | S902A | Sheep polyclonal | WB (1:2000) | |
| **GST** | DSTT | S902A | Sheep polyclonal | WB (1:2000) | |
| **HA-tag** | Abcam | ab9110 | Rabbit polyclonal | IF (1:500) | |
| **HuR/ELAVL1** | Proteintech | 66549-1-Ig | Mouse monoclonal | WB (1:2500) | |
| **Klf4** | R&D | AF3158 | Goat polyclonal | WB (1:1000) | |
| **Mono-Methyl Arginine [mme-R] MultiMab** | CST | 8015 | Rabbit monoclonal | WB (1:1000) | |
| **Nanog** | Bethyl | A300-397A-T | Rabbit polyclonal | WB (1:1000) | |
| **Oct4** | Abcam | ab19857 | Rabbit polyclonal | WB (1:1000) | |
| **PABP1** | CST | 4992S | Rabbit polyclonal | WB (1:1000) | |
| **pan Akt 40D4** | CST | 2920S | Mouse monoclonal | WB (1:100) | |
| **PAX6** | CST | D3A9V | Rabbit polyclonal | WB (1:1000) | |
| **RNF12 (1-271) 3rd bleed** | MRC PPU Reagents and Service | DU49042 | Sheep polyclonal | WB (1:2000) | |
| **SRPK1** | BD | 611072 | Mouse monoclonal | WB (1:1000) | |
| **SRPK2** | BD | 611118 | Mouse monoclonal | WB (1:1000) | |
| **TBR1** | Abcam | ab31940 | Rabbit polyclonal | WB (1:1000) | |
| **Thiophosphate ester antibody** | Abcam | ab92570 | Rabbit monoclonal | WB (1:1000) | |
| **Tubulin III β (TUBB3) Antibody** | Biolegend | 801202 | Chicken polyclonal | IF (1:100) | |
| **Tuj-1 (III β Tubulin, TUBB3)** | Novus Biological | NB100-1612 | Mouse Monoclonal | WB(1:5000) | |
| **Secondary antibodies** | | | | | |
| **AlexaFluor 488nm** | Invitrogen | A-11039 | Goat anti-chicken | IF (1:500) | |
| **AlexaFluor 488nm** | | | | | Invitrogen |
| **AlexaFluor 555nm** | LifeTech | A31570 | Donkey anti-mouse | IF (1:500) | |
| **AlexaFluor 594nm** | Invitrogen | A21207 | Donkey anti-rabbit | IF (1:500) | |
| **AlexaFluor 647nm** | LifeTech | A31571 | Donkey anti-mouse | IF (1:500) | |
| **HA-HRP** | Roche | 12013819001 | Rat | WB (1:5000) | |
| **IRDye® 680LD** | Li-COR | 926-68022 | Donkey anti-Mouse IgG Secondary Antibody | WB (1:10000) | |

| | | | | |
|---|---|---|---|---|
| **IRDye® 680RD** | Li-COR | 926-68073 | Donkey anti-Rabbit IgG Secondary Antibody | WB (1:10000) |
| **IRDye® 800CW** | Li-COR | 926-32212 | Donkey anti-Mouse IgG Secondary Antibody | WB (1:10000) |
| **IRDye® 800CW** | Li-COR | 926-32214 | Donkey anti-Goat IgG Secondary Antibody | WB (1:10000) |
| **Mouse IgG-HRP** | CST | 7076S | Horse polyclonal | WB (1:10000) |
| **Rabbit IgG-HRP** | CST | 7074S | Goat polyclonal | WB (1:10000) |
| **Sheep IgG-HRP** | MRC PPU Reagents and Service | SPI116 | Sheep polyclonal | WB (1:10000) |

#### Table S2. List of cDNA constructs

| Name | Spices | Assession | Plasmid details | Cat. no |
|---|---|---|---|---|
| **Fxr2 ex8 KO Single Guide G1 Single Vector + Cas9** | mouse | ENSMUSG00000018765 | pX459 Fxr2 ex8 KO Single Guide G1 | DU69909 |
| **Fxr2 ex8 KO Single Guide G2 Single Vector + Cas9** | mouse | ENSMUSG00000018765 | pX459 Fxr2 ex8 KO Single Guide G2 | DU69910 |
| **Paired gRNA sense strand** | mouse | ENSMUSG00000018765 | pBabeD P U6 Fxr2 exon 8 KO Sense A | DU69879 |
| **Paired gRNA anti-sense strand** | mouse | ENSMUSG00000018765 | pX335 Fxr2 ex8 KO Antisense A | DU69908 |
| **HA mouse Fxr2** | mouse | NM_011814.2 | pCAGGS puro HA mouse Fxr2 | DU61467 |
| **HA mouse Fxr2 S603A S605A** | mouse | NM_011814.2 | pCAGGS puro HA mouse Fxr2 S603A S605A | DU75153 |
| **HA mouse Fxr2 S402A S406A S449A S452A T453A S455A T457A S459A S603A S605A** | mouse | | pCAGGS puro HA mouse Fxr2 S402A S406A S449A S452A T453A S455A T457A S459A S603A S605A | DU76080 |
| **pPiggyBac HA mouse FXR2** | mouse | NM_011814.2 | pPiggyBac CAG Pr-mHA-FXR2-P2A | DU79162 |
| **GST 3C mouse Fxr2** | mouse | NM_011814.2 | pGEX6P1 mouse Fxr2 | DU61466 |
| **GST 3C mouse Fxr2 P476S P495N** | mouse | NM_011814.2 | pGEX6P1 mouse Fxr2 P476S P495N | DU61763 |
| **HA mouse Srpk2 F164E** | mouse | NP_033300.2 | pCAGGS puro HA mouse Srpk2 F164E | DU61802 |

| | | | | |
|---|---|---|---|---|
| **HA mouse Srpk2** | mouse | NP_033300.2 | pCAGGS puro HA mouse Srpk2 | DU61769 |
| **HA mouse Srpk2 F164E** | mouse | NP_033300.2 | pCAGGS puro HA mouse Srpk2 F164E | DU61802 |

### SUPPLEMENTARY FIGURE LEGENDS

#### Figure S1 Generation of *Fxr2*$^{-/-}$ mESC clones

(A) Structure of the mouse *Fxr2* gene. The indicated guide RNA sequences targeting exon 8 were designed and used in initial testing. (B) *Fxr2*$^{+/+}$ mESCs were control transfected or transfected with paired guide (pg)RNAs, pBabeD P U6 Fxr2 ex 8 KO sense pgRNA + puromycin resistant cassette and pX335 Fxr2 ex8 KO anti-sense pgRNA + Cas9 D10A nickase or pX459 ex8 KO single guide (sg)RNA1 sgRNA2 containing wild-type Cas9 containing plasmids and analysed by immunoblotting for FXR2. ERK1/2 is included as a loading control. (C) *Fxr2*$^{+/+}$ mESCs and indicated *Fxr2*$^{-/-}$ mESC clones were analysed by LI-COR immunoblotting for FXR2. ERK1/2 is included as a loading control. (D) Schematic of the alleles identified by genomic sequencing of the indicated *Fxr2*$^{-/-}$ mESC clones.

#### Figure S2 FXR2 phosphopeptide mapping *in vitro* and *in vivo*

(A) Targeted phosphoproteomic quality control; *Fxr2*$^{+/+}$ mESCs were transfected with HA-FXR2 and treated with DMSO or 2μM SRPKIN-1 for 4 h followed by anti-HA immunoprecipitation of HA-FXR2, SDS-PAGE and Coomassie staining. The indicated HA-FXR2 bands were excised for purification via tryptic digestion and LC-MS/MS analysis. (B) Statistical analysis of Extracted Ion Chromatogram (XIC) values for abundance of other significantly downregulated FXR2 phosphopeptides following DMSO and SRPKIN-1 treatment. Data are presented as mean ± standard error (SEM). Statistical significance was determined by paired T-test. (C) Purified GST-FXR2 and untagged FXR2 recombinant proteins analysed by SDS-PAGE and Coomassie blue staining (left), and by immunoblotting with GST (middle) and FXR2 (right) antibodies. Predicted full-length GST-FXR2 (101 kDa) and untagged FXR2 (74 kDa) bands are indicated.

**Figure S3. PiggyBac-mediated rescue of HA-FXR2 expression in *Fxr2*$^{-/-}$ mESCs**

(A) An *Fxr2*$^{-/-}$ mESC single cell clone was co-transfected with pPiggyBac CGC Pr-HA-FXR2 (mouse) - P2A and Super PiggyBac Transposase expression vector. Stably expressing *Fxr2*$^{-/-}$ mESC + HA-FXR2 were single cell sorted and screen for endogenous expression using immunoblotting (IB) for total FXR2, FXR2 pS602/604 and HA-tag. Vinculin and β-Actin were used as loading controls. (B) HA-FXR2 protein complexes co-immunoprecipitated from *Fxr2*$^{-/-}$ mESC + HA-FXR2 (subclone 18 Figure S3A) and *Fxr2*$^{-/-}$ mESC parental line treated with vehicle or SRPKIN-1 (2μM) for 4 h using anti-HA magnetic beads. HA-FXR2 protein complexes were eluted from beads using 2 mg/mL HA-peptide and 20 μg of protein input and 10% of each eluate from 6 biological replicates analysed by immunoblotting. FXR2, pS602/604 FXR2, FXR1 and HA-tag were. β-Actin was used as a loading control. (C) Venn diagram of proteins identified as significantly enriched in HA-FXR2 complexes from DMSO and SRPKIN-1 treated samples. Of a total of 251 HA-FXR2 interacting proteins identified, 140 were identified as significantly enriched in both DMSO and SRPKIN-1 treated cells.

**Figure S4 Functional annotation of FXR2-interacting protein in mESC**

251 FXR2-interacting proteins were subjected to functional enrichment analysis using DAVID bioinformatic tool. The list of all proteins detected via AP-MS DIA analysis was used as background. FXR2-interacting proteins were analysed for Biological Process

and Molecular Function enrichment characteristic based on UniProt keywords annotation (KWUP). Results are presented as bubble plot with size of the bubble corresponding to count of the proteins within KW_UP on 'X' axis, –Log10 (p.value) on 'Y' axis representing enrichment unlikely to occur by random chance and heat map for Fold Enrichment referring to significance of annotation cluster that is calculated as ratio of proteins within the term vs proteins expected in the background. RStudio was used to present data.

**Figure S5 AP-MS data for selected SRPK-dependent FXR2 interacting proteins**

Box plots representing normalised intensity of SRPK-phosphorylation dependent FXR2 interacting proteins. Specifically, interacting FXR2 proteins in DMSO and SRPKIN-1 treated $Fxr2^{-/-}$ + HA-FXR2 mESC. Imputed data is represented as ‘x’.

### Figure S1

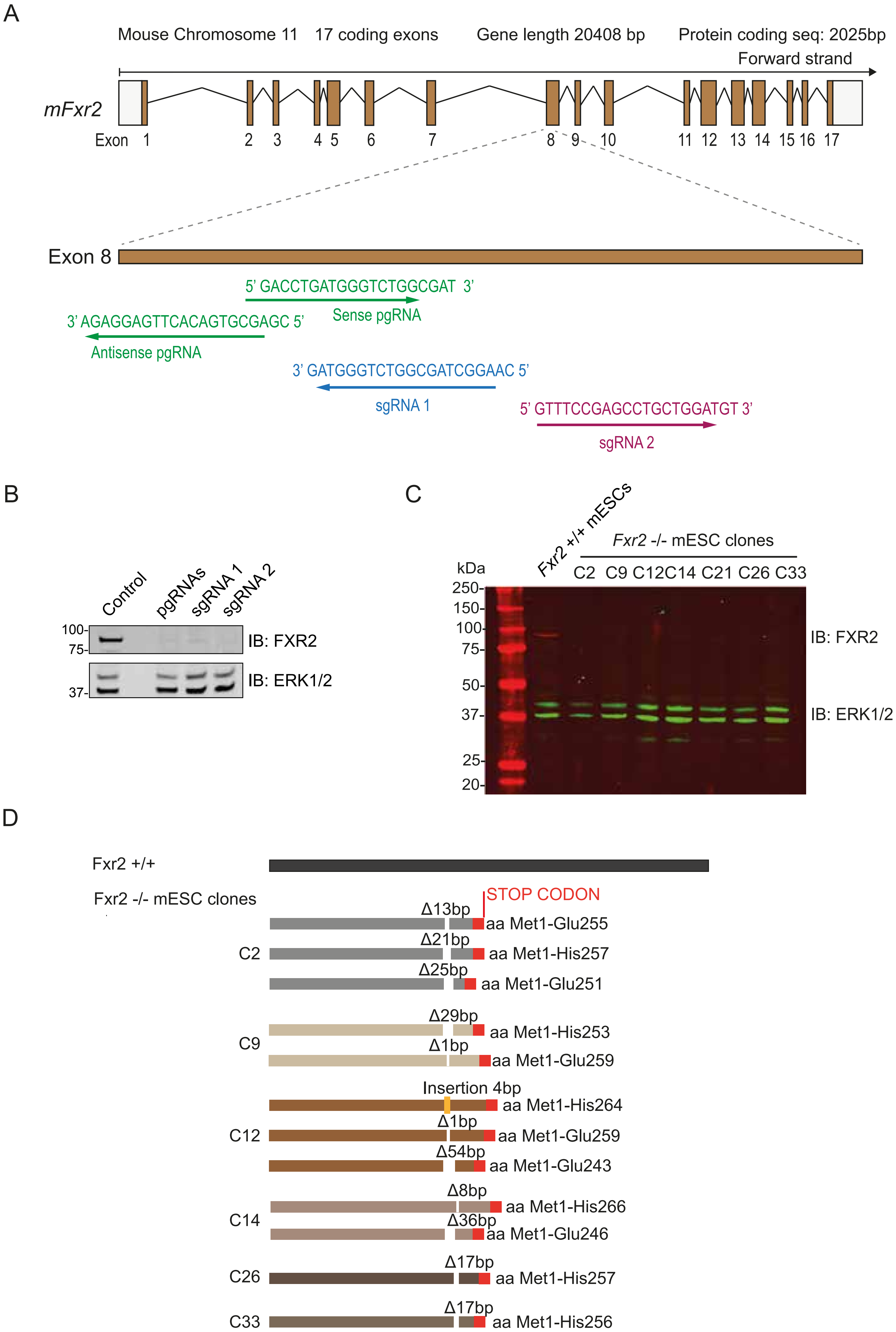

A
Mouse Chromosome 11
17 coding exons
Gene length 20408 bp
Protein coding seq: 2025bp
Forward strand
mFxr2
Exon 1 2 3 4 5 6 7 8 9 10 11 12 13 14 15 16 17
Exon 8
5’ GACCTGATGGGTCTGGCGAT 3’
Sense pgRNA
3’ AGAGGAGTTCACAGTGCGAGC 5’
Antisense pgRNA
3’ GATGGGTCTGGCGATCGGAAC 5’
sgRNA 1
5’ GTTTCCGAGCCTGCTGGATGT 3’
sgRNA 2
B
Control
pgRNAs
sgRNA 1
sgRNA 2
100-
75-
IB: FXR2
37-
IB: ERK1/2
C
Fxr2 +/+ mESCs
Fxr2 -/- mESC clones
C2 C9 C12 C14 C21 C26 C33
kDa
250-
150-
100-
75-
50-
37-
25-
20-
IB: FXR2
IB: ERK1/2
D
Fxr2 +/+
Fxr2 -/- mESC clones
STOP CODON
C2
Δ13bp aa Met1-Glu255
Δ21bp aa Met1-His257
Δ25bp aa Met1-Glu251
C9
Δ29bp aa Met1-His253
Δ1bp aa Met1-Glu259
C12
Insertion 4bp aa Met1-His264
Δ1bp aa Met1-Glu259
Δ54bp aa Met1-Glu243
C14
Δ8bp aa Met1-His266
Δ36bp aa Met1-Glu246
C26
Δ17bp aa Met1-His257
C33
Δ17bp aa Met1-His256

### Figure S2

**A**

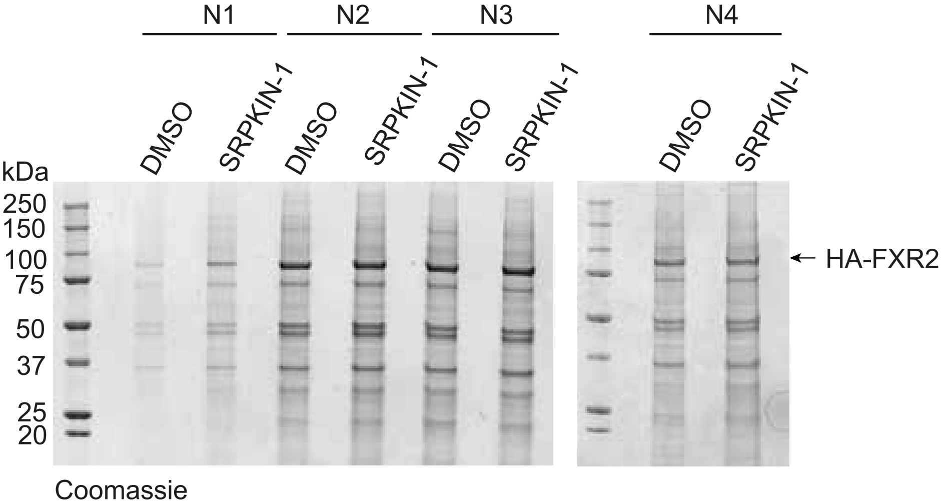

**B**

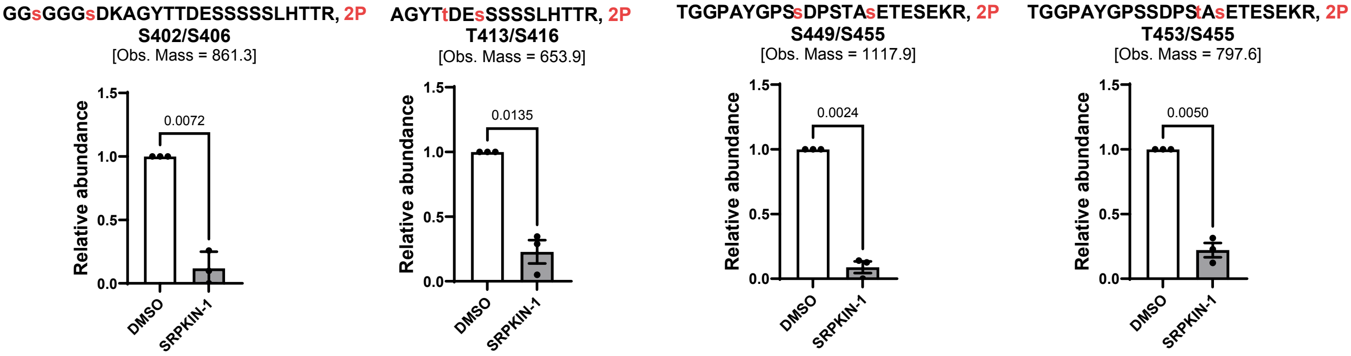

**C**

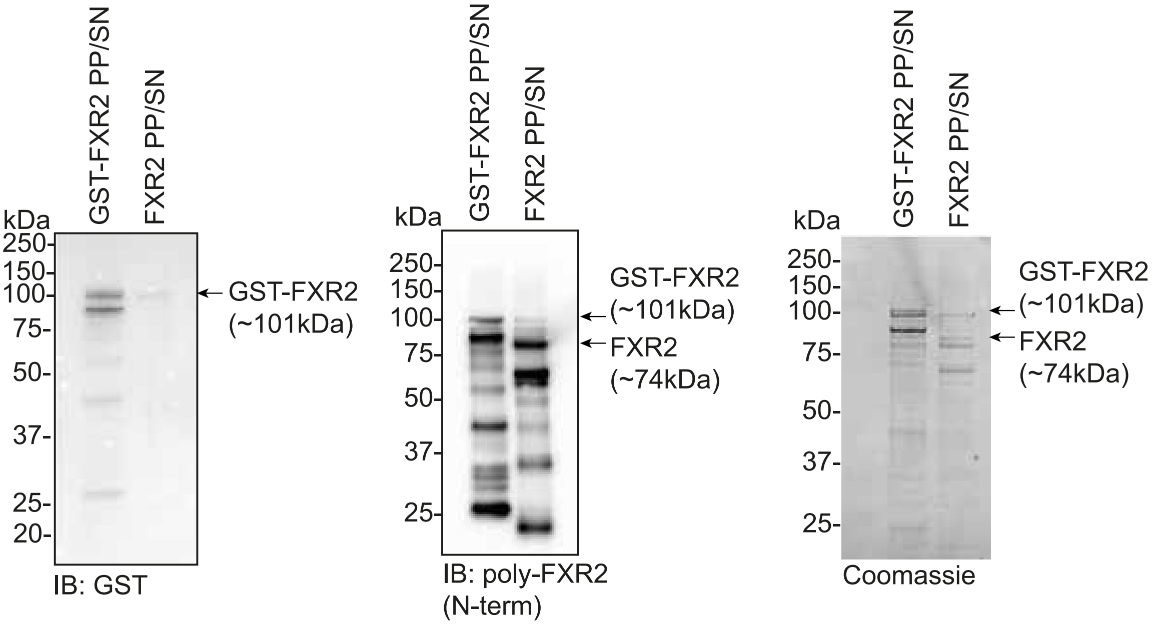

### Figure S3

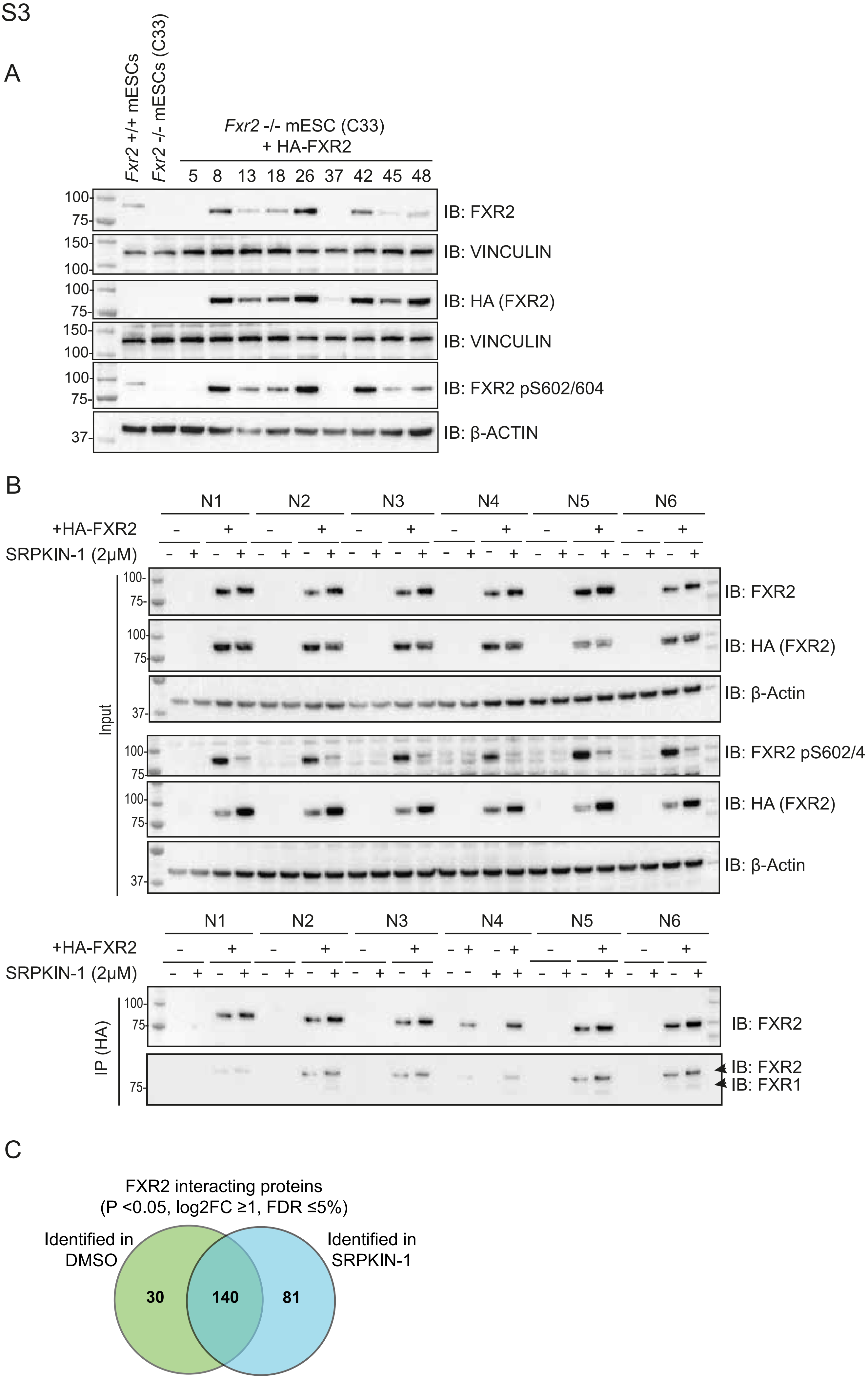

A
Fxr2 +/+ mESCs
Fxr2 -/- mESCs (C33)
Fxr2 -/- mESC (C33) + HA-FXR2
5 8 13 18 26 37 42 45 48
100- 75- IB: FXR2
150- 100- IB: VINCULIN
100- 75- IB: HA (FXR2)
150- 100- IB: VINCULIN
100- 75- IB: FXR2 pS602/604
37- IB: β-ACTIN
B
N1 N2 N3 N4 N5 N6
+HA-FXR2 - + - + - + - + - + - +
SRPKIN-1 (2µM) - + - + - + - + - + - + - + - + - + - + - + - +
Input
100- 75- IB: FXR2
100- 75- IB: HA (FXR2)
37- IB: β-Actin
100- 75- IB: FXR2 pS602/4
100- 75- IB: HA (FXR2)
37- IB: β-Actin
N1 N2 N3 N4 N5 N6
+HA-FXR2 - + - + - + - + - + - + - +
SRPKIN-1 (2µM) - + - + - + - + - + - + - - + + - + - + - + - +
IP (HA)
100- 75- IB: FXR2
75- IB: FXR2
IB: FXR1
C
FXR2 interacting proteins
(P <0.05, log2FC ≥1, FDR ≤5%)
Identified in DMSO
Identified in SRPKIN-1
30
140
81

### Figure S4

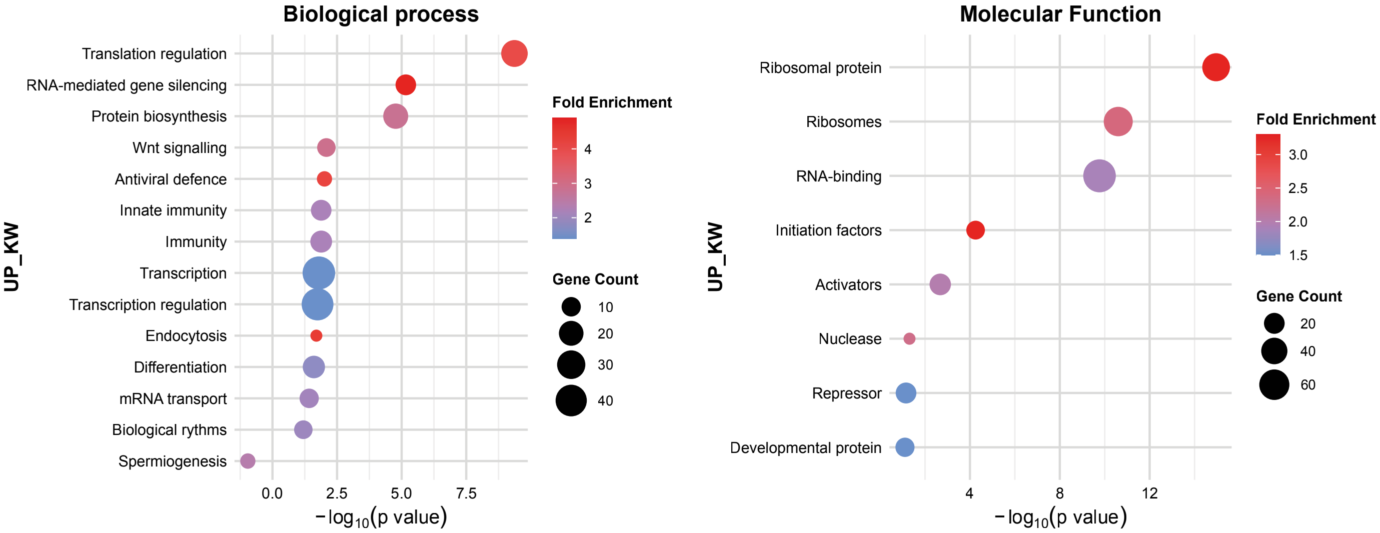

Biological process
UP_KW
Translation regulation
RNA-mediated gene silencing
Protein biosynthesis
Wnt signalling
Antiviral defence
Innate immunity
Immunity
Transcription
Transcription regulation
Endocytosis
Differentiation
mRNA transport
Biological rythms
Spermiogenesis
0.0 2.5 5.0 7.5
$-\log_{10}(\text{p value})$
Fold Enrichment
4
3
2
Gene Count
10
20
30
40
Molecular Function
UP_KW
Ribosomal protein
Ribosomes
RNA-binding
Initiation factors
Activators
Nuclease
Repressor
Developmental protein
4 8 12
$-\log_{10}(\text{p value})$
Fold Enrichment
3.0
2.5
2.0
1.5
Gene Count
20
40
60

### Figure S5

**A**

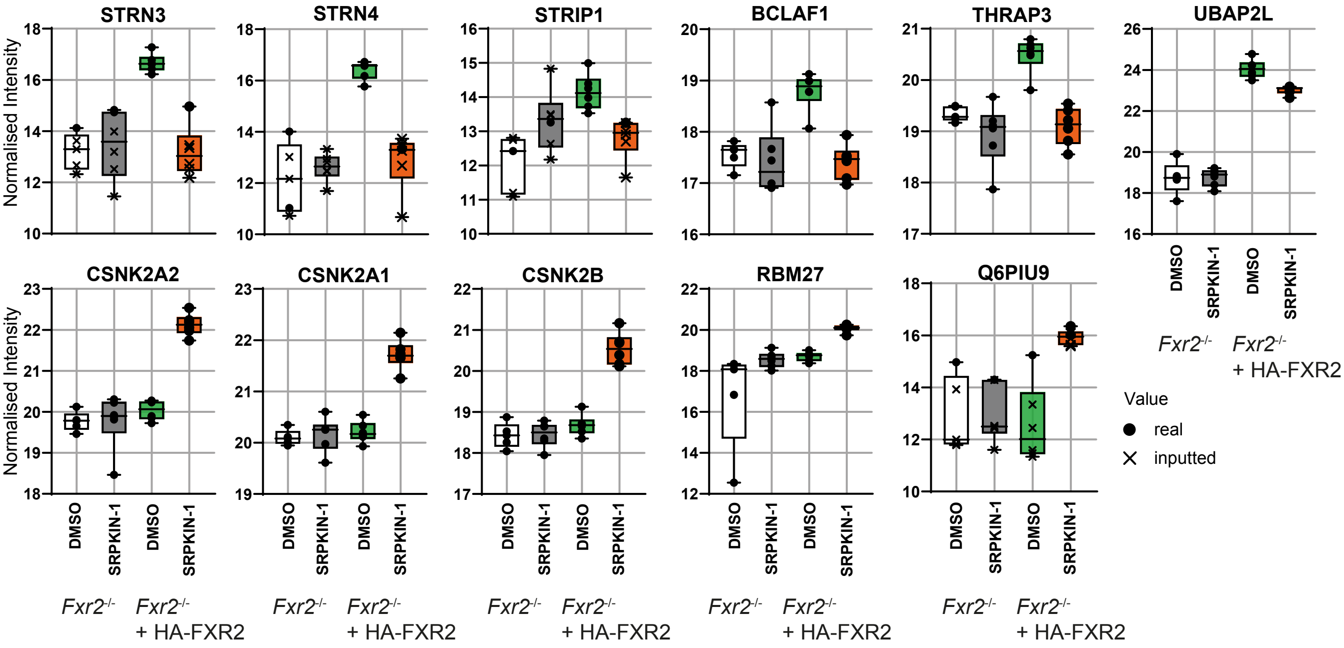

Normalised Intensity
STRN3
18 16 14 12 10
STRN4
18 16 14 12 10
STRIP1
16 15 14 13 12 11 10
BCLAF1
20 19 18 17 16
THRAP3
21 20 19 18 17
UBAP2L
26 24 22 20 18 16
DMSO
SRPKIN-1
DMSO
SRPKIN-1
Fxr2 $^{-/-}$
Fxr2 $^{-/-}$ + HA-FXR2
Normalised Intensity
CSNK2A2
23 22 21 20 19 18
DMSO
SRPKIN-1
DMSO
SRPKIN-1
Fxr2 $^{-/-}$
Fxr2 $^{-/-}$ + HA-FXR2
CSNK2A1
23 22 21 20 19
DMSO
SRPKIN-1
DMSO
SRPKIN-1
Fxr2 $^{-/-}$
Fxr2 $^{-/-}$ + HA-FXR2
CSNK2B
22 21 20 19 18 17
DMSO
SRPKIN-1
DMSO
SRPKIN-1
Fxr2 $^{-/-}$
Fxr2 $^{-/-}$ + HA-FXR2
RBM27
22 20 18 16 14 12
DMSO
SRPKIN-1
DMSO
SRPKIN-1
Fxr2 $^{-/-}$
Fxr2 $^{-/-}$ + HA-FXR2
Q6PIU9
18 16 14 12 10
DMSO
SRPKIN-1
DMSO
SRPKIN-1
Fxr2 $^{-/-}$
Fxr2 $^{-/-}$ + HA-FXR2
Value
real
inputted
